# Multicolor Electron Microscopy via Molecular Cathodoluminescence

**DOI:** 10.64898/2026.12.08.772419

**Authors:** Sohaib Abdul Rehman, Debsankar Saha Roy, Jeremy B. Conway, Gabrielle Paniccia, Ren Deng, Carolyn Elya, Maxim B. Prigozhin

## Abstract

Cellular processes depend on an interplay between biomolecules and their ultrastructural context. Fluorescence and electron microscopy provide complementary information about these distinct cellular features. However, combining structural information with molecular specificity remains a central challenge. To bridge this gap, we introduce a multicolor electron microscopy technique based on optical excitation of small-molecule fluorescent dyes with free electrons, a process known as cathodoluminescence (CL). We evaluate the suitability of fluorescent dyes as molecular probes for CL imaging by measuring their photon budgets, electrobleaching kinetics, achievable spatial resolution and the ability to distinguish spectrally distinct dyes. We then demonstrate multicolor EM imaging beyond the diffraction limit of light, with intrinsic registration between images collected in parallel through electron-scattering and multiple CL spectral channels. We also apply CL imaging to mammalian cells and fungus-infected fruit flies to visualize dye-labelled nuclei and mitochondria alongside structural information from electron imaging. Finally, we use CL to investigate the redistribution of these organelles as well as structural changes during fungal germination. Together, our findings establish small-molecule dyes as cathodoluminescent molecular probes, or “cathodophores”, enabling simultaneous structural and molecular imaging with free electrons.

## Main

A protein’s role in a cellular process is determined not only by its molecular identity, but also by its location within a cell, compartmentalization within its local ultrastructural environment, and proximity to other biomolecular partners. Yet simultaneously acquiring both multispecies molecular and ultrastructural information remains challenging because proteins and membranes are typically visualized using orthogonal contrast mechanisms—fluorescence and electron scattering, respectively—forcing a choice between the two. These complementary capabilities can be combined through correlative light and electron microscopy (CLEM), in which the same sample is sequentially imaged with both fluorescence and electron microscopes.^1,2^ However, registration of electron and fluorescence images is challenging because these signals originate from different sample features and are acquired at vastly different spatial resolution. To combine molecular and ultrastructural information within a single imaging system, strategies have been developed to visualize proteins directly in EM. These approaches involve molecular tags that generate electron contrast, for example through heavy-metal recruitment^3–10^ or through tags with distinct morphologies that can be distinguished in EM.^11–16^ But because these tags are imaged in the same electron-scattering channel that is used for ultrastructural imaging, they can be difficult to detect within structurally complex samples, and their multiplexing is inherently limited.

An alternative strategy for achieving multicolor EM is to shift molecular readout from electron scattering to an optical channel using cathodoluminescence (CL). In CL microscopy, the electron beam locally excites light emission in multiple color channels as it scans across the sample.^17^ Because the optical and the electron-scattering signals are acquired simultaneously at each pixel, they are all intrinsically registered at the nanoscale. Although CL emission is optical, the resulting images can be super-resolved because their spatial resolution is determined by the electron-sample interaction volume and not by the diffraction limit of light (**Fig. 1a,b**). The result is a far-field, super-resolution, multicolor optical microscopy technique that is intrinsically co-registered with ultrastructural imaging by EM. Since CL relies on optical readout, it can leverage the organic small-molecule dyes widely used in fluorescence microscopy. Previous studies demonstrated that organic dyes can show CL^18–24^, with the CL spectra of some organic compounds matching their UV fluorescence spectra^25^. However, the application of organics dyes as molecular labels for CL imaging requires answering fundamental questions about their photophysical behavior under electron irradiation. Can a sufficient number of photons be collected from dye molecules before electron-beam induced damage to leverage the nanoscale spatial resolution of EM? What is the relationship between CL and fluorescence properties of dyes, and can spectrally distinct dyes be identified for multicolor CL imaging? And can CL and electron-scattering signals be acquired simultaneously in dye-labeled samples?

**Figure 1:**
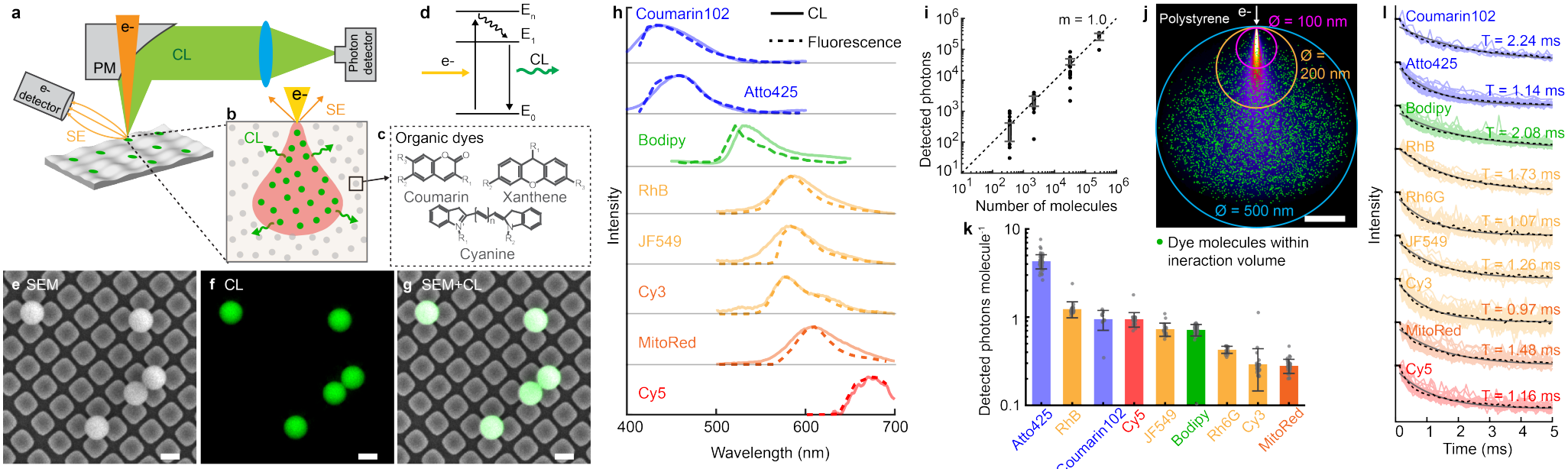
Small-molecule fluorescent dyes as cathodoluminescent probes. **a)** Schematic of CL imaging, in which the same electron beam generates intrinsically registered electron and optical signals. CL was collected using a parabolic mirror (PM) and focused on a photon detector. Electron signal was collected using electron-detectors of the SEM. **b)** Illustration of the electron–sample interaction volume. Fluorescent dyes within the interaction volume showed optical emission, CL. **c)** chemical structures of the three fluorescent dye families used for CL imaging. **d)** A hypothetical energy level diagram and transitions involved in free-electron-induced optical emission from organic dyes. **e,f)** SEM and CL images, respectively, of Rhodamine B-loaded 1-µm-diameter polystyrene beads on a nanogrid substrate. The SEM image shows the morphology of the beads and the nanogrid and the CL image shows optical emission from the beads. CL was collected in the spectral range of 560–624 nm, corresponding to the emission spectrum of Rhodamine B. **g)** Merged SEM and CL image showing their inherent registration. **h)** CL and fluorescence spectra of eight organic dyes. **i)** Scaling of CL signal with the number of dye molecules. The number of dye molecules was varied by changing the diameter of Coumarin 102-loaded polystyrene beads. The slope, *m*, of the linear fit corresponds to the photon budget of Coumarin 102 dye. **j)** 2D histogram of electron energy loss within polystyrene under electron-beam excitation at a beam energy of 4 keV. Circles show the different bead diameters used to vary the number of dye molecules within the electron interaction volume for the calculations in i. Green dots show dye molecules within the electron interaction volume, defined as the region within which 90% of the incident electron-beam energy is deposited. **k)** Detected CL photons per molecule from nine organic dyes, determined using polystyrene beads loaded with a known concentration of dyes. **l)** Bleaching profiles of the dyes and the corresponding bleaching time constants. **Scale bars** in e–g, 1 µm; j, 100 nm. **Pixel intensity scaling**: f) 10–150 photons.

Here, we address these questions and, thereby, establish organic small-molecule fluorescent dyes as molecular probes for CL-based multicolor EM. We determine the key parameters that dictate the performance of small-molecule dyes under free-electron excitation, including emission spectra, molecular photon budget, detection sensitivity, and spatial resolution. By characterizing the temporal evolution of auto-CL background and CL emission from dyes, we determined the imaging conditions for sensitive detection of dyes before electron-beam-induced damage. Building on this understanding, we achieve sub-diffraction-limit, multicolor CL imaging of dye-loaded polystyrene beads, with intrinsic registration between the electron-scattering and CL spectral images. We then extend dye-based CL imaging to biological samples using established fluorescence labeling protocols and demonstrate multicolor molecular imaging alongside structural information from EM. Together, these results extend decades of advances in fluorescent dye and molecular labeling technologies to EM.

### Small-molecule dyes emit spectrally distinct cathodoluminescence

One of the key questions motivating this work was whether small-molecule fluorescent dyes retain the necessary photophysical properties under free-electron excitation to function as cathodoluminescent probes for multicolor EM (**Fig. 1a-d**). The photophysical behavior of fluorescent dyes under optical excitation is well characterized, including excitation and emission spectra, brightness, saturation intensities, photobleaching rates and photon budgets.^26–29^ However, their response to free electrons and the parameters determining their performance under such high-energy, highly non-resonant excitation remain largely unknown. For CL imaging of dyes, we integrated a scanning electron microscope (SEM) with an optical detection system. CL was collected using a parabolic mirror, spectrally separated and focused onto photomultiplier tubes (PMTs) (**Fig. 1a, SI Fig. 1**).

To investigate CL from dyes we used dye-loaded polystyrene beads^30,31^, which offered several key benefits. First, these beads were visible in electron images, which permitted identifying dye-containing regions for CL characterization. Second, the polystyrene matrix allowed dyes to be uniformly dispersed at controllable concentrations under vacuum. Lastly, polystyrene beads were commercially available in different sizes, which allowed systematic investigation of CL as a function of sample thickness. **Fig. 1e,f** shows SEM and CL images of beads containing Rhodamine B, a common fluorescent dye, on a nanogrid substrate. The nanogrid generated contrast only in the secondary electron image, providing a useful reference for comparing electron and CL images. The beads were also visible in the electron image, indicating spatial locations where dye-based CL was expected. Indeed, CL was detected specifically at the bead locations and predominantly in the spectral channel corresponding to Rhodamine B emission. This result confirmed that electron-beam excitation generated detectable optical emission from the dye, which was inherently aligned with the SEM image (**Fig. 1g**.)

Next, we asked if CL emission is a general property of fluorescent dyes across the visible spectrum, and if so, whether their fluorescence spectral characteristics are retained under electron excitation. We tested commonly used fluorescent dyes, including Atto, Bodipy, Cyanine, Rhodamine, Janelia Fluor and MitoTracker. All tested dyes produced detectable CL, with the CL spectra closely matching their fluorescence counterparts (**Fig. 1h**, for analysis see **SI note 3 and SI Figures 2–4**). Such a similarity between CL and fluorescence spectra suggested that in both cases, emission occurred from the same emissive electronic excited states, even though electron beam energies were over three orders of magnitude higher (3–15 keV) than the photon energies used for optical excitation (1.8–3.1 eV). Overall, these results demonstrated that, based on their emission spectra, fluorescent dyes could serve as distinguishable multicolor cathodoluminescent labels—cathodophores—across the visible spectrum.

Next, we determined the sensitivity of dye-based CL imaging by estimating the number of photons detected from each dye molecule before it electrobleached. We quantified this molecular photon budget using polystyrene beads loaded with known concentrations of dyes (for analysis, see **SI note 4** and **SI Figures 5–8**). As expected, CL signal increased linearly with the number of excited dye molecules, which were varied by changing the bead size (**Fig. 1i,j**). We then used 1-µm-diameter beads to compare the photon budget across dyes. The detected photon budget varied considerably across dyes. For example, Atto 425 had the highest photon budget, with an average of 4.3 photons detected per molecule, whereas MitoTracker Red and Cy3 had the lowest, with an average of 0.3 photons detected per molecule (**Fig. 1k**). Along with the photon budget, detection sensitivity also depended on the background CL, which was primarily due to the auto-CL, i.e., signal from sample components other than the dye. We found that auto-CL increased with electron exposure (**SI Fig. 5**), potentially due to electron-beam-induced generation of luminescent centers within the sample.^32,33^ Auto-CL had a broadband spectrum that could interfere with the dye signal (**SI Fig. 4**). To minimize the impact of auto-CL, we matched the beam dwell time to the bleaching lifetime of the dyes, and measured CL from dyes relative to control samples, i.e., samples without dyes, imaged under identical conditions. Together these results showed that, for a given dye, the number of molecules required for detection depended on its photon budget and auto-CL from the sample, ranging from tens to hundreds of molecules (**SI Fig. 16**).

Despite differences in CL brightness, all tested dyes showed similar electrobleaching behavior, with electrobleaching time constants in the 1–2.5 ms range (**Fig. 1l** and **SI Fig. 12**). This electrobleaching rate primarily depended on the local energy deposited within the interaction volume, which varied with the scanning pixel size and the beam energy for a given beam current but was virtually independent of the dye type (see **SI Fig. 10–14**). In addition, we did not observe a correlation between CL photon budget and molecular fluorescence brightness (**SI Fig. 15**). One possible explanation for this lack of correlation is that under electron excitation, the deposited energy populated multiple high-energy electronic states before relaxation to the emissive state or dissipation through non-radiative pathways. These pathways would not be accessed in fluorescence, and branching probabilities between radiative emission and dissipation would depend on the electronic structure of each dye. Moreover, electrobleaching could result in radiolysis of dye molecules, which is different from photobleaching from optically populated excited states. These differences in excitation and relaxation pathways, as well as electrobleaching, could alter the efficiency with which absorbed energy is converted into emitted photons under free-electron excitation.

### Super-resolved and multicolor optical imaging via free-electron excitation

Next, we asked whether CL from fluorescent dyes can be imaged with sub-diffraction-limit resolution. To answer this question, we imaged fluorescent dye-loaded 100-nm-diameter polystyrene beads, which were smaller than the diffraction limit of visible light, using both CL and confocal fluorescence microscopy (**Fig. 2**). Although the detected optical emission was diffraction limited for both techniques, CL images had sub-diffraction resolution (**Fig. 2a,b**). This seemingly counterintuitive result was due to the sub-diffraction-limit electron-sample interaction volume within the beads. CL imaging using a scanned electron beam involves counting photons at each beam position, i.e., pixel, and the spatial resolution of CL images is determined by the electron-sample interaction volume. This volume depends on beam energy, sample density, and sample thickness^34,35^, and can be smaller than the optical diffraction limit (**SI Fig. 9**). As a result, individual beads could be resolved in both SEM and CL images even in sample regions that were densely populated with beads (**Fig. 2c,d**). In contrast, closely spaced beads could not be resolved in confocal fluorescence microscopy (**Fig. 2e**, see arrows in **Fig. 2c–e**). Two-dimensional Gaussian fits to the intensity profiles of individual beads gave standard deviations (σ) of 40 nm in the SEM secondary electron channel, 32 nm in CL, and 232 nm in confocal images (**Fig. 2f–i**). The smaller apparent bead size in CL than in SEM was likely due to the two signals originating from different regions of the interaction volume: the secondary electron signal originated primarily from near the bead surface, whereas CL originated throughout the interaction volume (**SI Figs. 17,18**). These results showed that electron-beam excitation enabled super-resolved optical imaging of fluorescent dyes.

**Figure 2:**
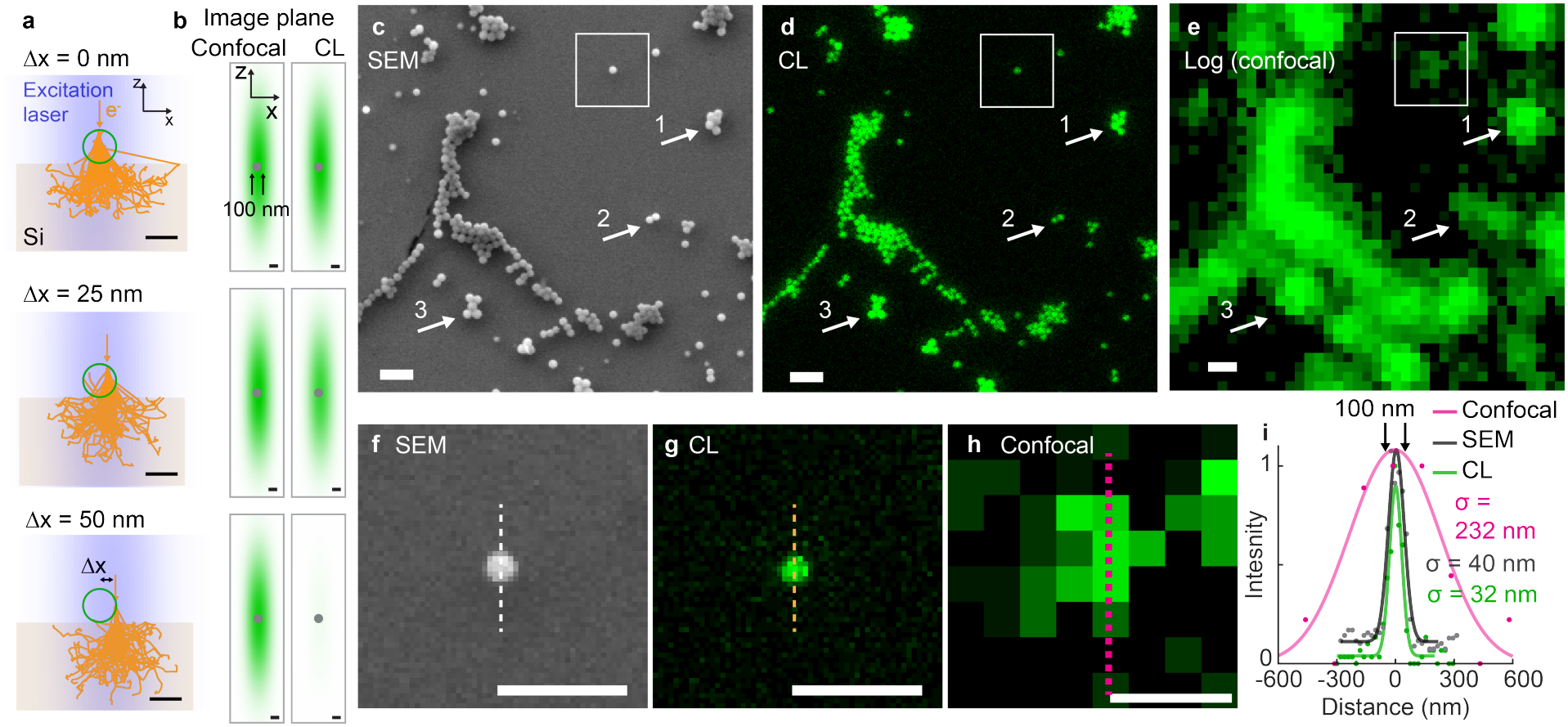
Super-resolution CL imaging using small-molecule dyes. **a)** Electron trajectory simulations of a 4 keV electron beam incident on a dye-loaded polystyrene bead of 100 nm diameter placed on a Si substrate. *x-z* cross-sections of the interaction volume are shown at three distances, *Δx*, of the electron beam from the bead center, *Δx* = 0, 25, and 50 nm. Diffraction-limited optical excitation of the bead with a focused laser beam is also shown in blue. **b)** Simulated x-z cross-sections of the confocal and CL PSFs in the image plane for the beam positions shown in a. Emission triggered by optical excitation is largely unchanged over the simulated *Δx* values, whereas CL decreases as the electron interaction volume within the bead decreases with increasing *Δx* values. **c,d)** SEM and CL images, respectively, of dye-loaded polystyrene beads of 100 nm in diameter on a Si substrate. **e)** Confocal fluorescence image of the same region displayed on a logarithmic intensity scale. Arrows in d–e show dense bead regions which could be resolved in the SEM and CL images but not in the confocal image. **f–h)** Zoomed-in SEM, CL, and confocal images of the region containing a single bead marked in c–e. The confocal image in h is shown on a linear intensity scale. **i)** Intensity profiles along the dotted lines in f–h. The profiles show Gaussian fits to the data points shown as dots. **Scale bars**: a,b) 100 nm; c–h) 500 nm. **Pixel intensity scaling**: d) 0–30 photons; g) 0–20 photons.

We next asked whether dye-based CL imaging could be extended to multiple colors by identifying spectrally distinct dyes in the same field of view. To this end, we prepared 1-µm-diameter polystyrene beads containing three spectrally distinct dyes: Atto 425, Rhodamine B, and Cy5 (**Fig. 3a**). Individual beads could be resolved in both SEM and CL images, and the dye within each bead could be classified from the CL image, where each bead emitted predominantly in one of the three spectral channels (**Fig. 3b,c**) (see Materials and Methods for detailed detection parameters). Even densely packed beads could be spectrally distinguished (**Fig. 3d–i).** Because the three dyes were excited by the same electron beam, the corresponding spectral images were inherently registered and could be directly overlaid without correction for chromatic or other optical aberrations. These results demonstrated the multiplexing capability enabled by CL and highlighted a key advantage of optical readout: CL from spectrally distinct dyes could be used as a contrast mechanism orthogonal to electron scattering to achieve multicolor EM.

**Figure 3:**
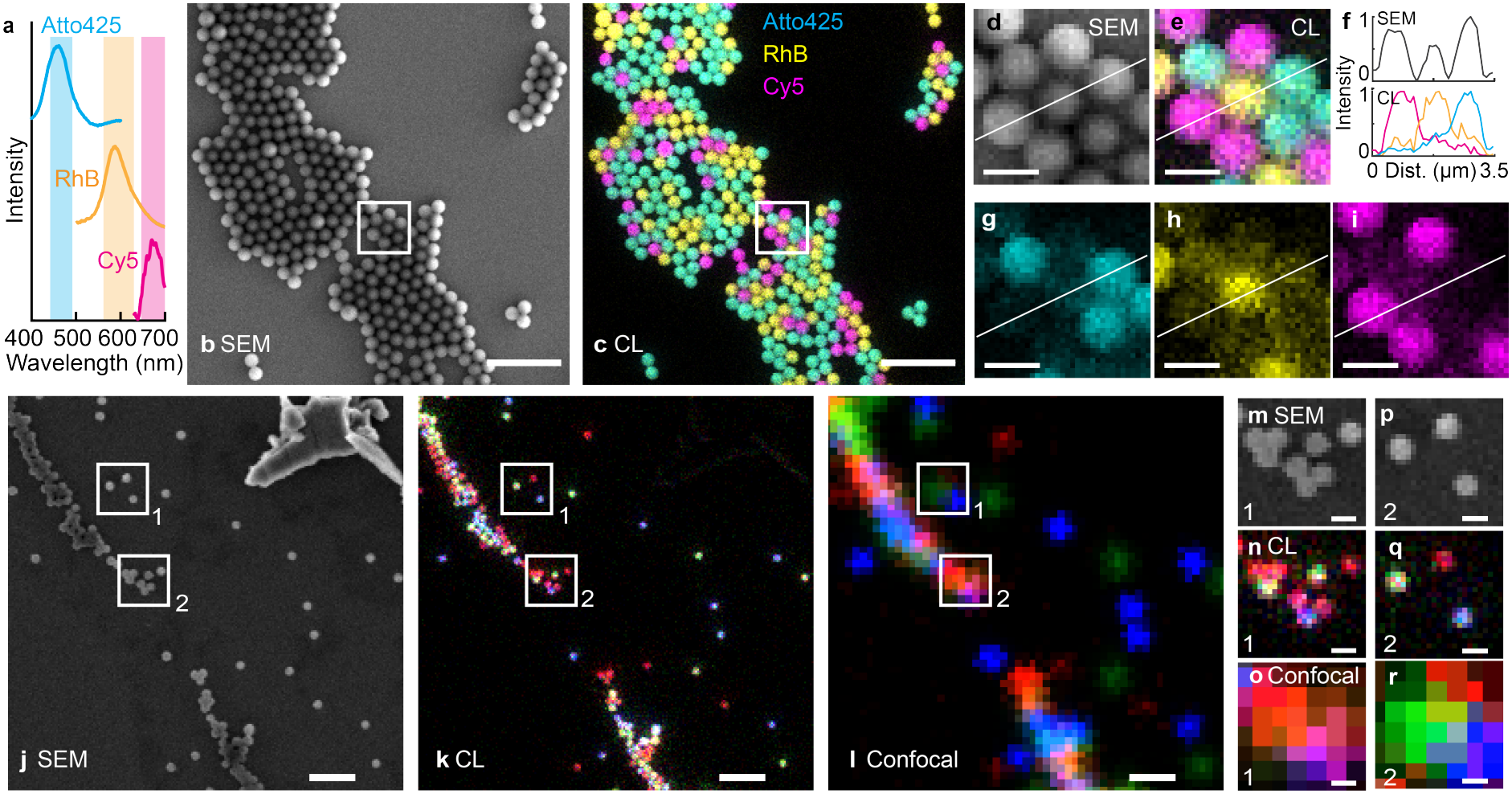
Multicolor cathodoluminescence imaging of dye-loaded beads. **a)** CL spectra of the three dyes used for multicolor CL imaging, Atto425, RhB, and Cy5. Shaded regions show transmission bands of the optical filters used for multicolor imaging. **b,c)** SEM and merged multicolor CL images, respectively, of 1-µm-diameter polystyrene beads loaded with Atto425, RhB, or Cy5. **d,e)** Zoomed-in SEM and multicolor CL images of the region marked in b,c. **f)** Intensity profiles along the lines marked in d,e. **g,h,i)** Images of beads in distinct CL channels corresponding to Atto425, RhB, and Cy5, as shown in a. The multicolor CL image in e was obtained by merging these channels. **j,k)** SEM and multicolor CL images, respectively, of 175-nm-diameter dye-loaded polystyrene beads of three distinct emission colors. **l)** Confocal image of the same region. **m,n,o)** Zoomed-in SEM, CL, and confocal images of the region marked as 1 in j–l. **p,q,r)** Zoomed-in SEM, CL, and confocal images of the region marked as 2 in j–l. **Scale bars**: b,c) 5 µm; d,e,g–i) 1 µm; j–l) 1 µm; m–r) 200 nm. **Pixel intensity scaling**: c,e,g,h,i) Atto425: 0–84 photons, RhB: 0–35 photons, Cy5: 0–38 photons; k,n,q) blue: 0–19 photons, green: 0–12 photons, red: 0–11 photons.

We also demonstrated sub-diffraction-limit multicolor CL-based optical imaging using 175-nm-diameter polystyrene beads containing three spectrally distinct dyes with emission maxima at 515 nm (blue), 560 nm (green) and 660 nm (red). SEM, CL, and confocal images of a representative region are shown in **Fig. 3j–l**. Individual beads could be resolved in both SEM and CL images, and the dyes within them could be classified from the CL image. On the other hand, in confocal microscopy, only the beads separated by a distance greater than the optical point spread function could be classified, and those in dense regions could neither be resolved nor classified (**Fig. 3m–r**). Multicolor CL imaging confirmed that the detected CL signal originated from the dye molecules within each imaged bead and was not due to auto-CL of polystyrene beads or nonlocal excitation caused by stray electrons exciting other beads within the sample or SEM components.^36,37^ Together, these results showed that fluorescent dyes can be used for multicolor sub-diffraction-limit imaging via free-electron excitation.

### Dyes as cathodoluminescent molecular probes for biological imaging

Our final goal was to demonstrate multicolor CL imaging in biological samples labeled with fluorescent dyes and prepared for SEM imaging. We first imaged mammalian HEK293T cells cultured on a nanogrid substrate and stained with Hoechst and MitoTracker Red dyes, which are common fluorescent markers for nuclei and mitochondria, respectively. In the electron image, cellular features and the nanogrid substrate were visible (**Fig. 4a**), whereas the CL image showed Hoechst localized to nuclei and MitoTracker Red distributed throughout the cytoplasm, corresponding to the intracellular organization of mitochondria (**Fig. 4b**). The electron and CL images could be directly overlaid (**Fig. 4c**). The cells that were not stained with a dye produced auto-CL signal that was not localized to nuclei or mitochondria (**SI Fig. 19**). We also extended dye-based CL imaging to a more structurally complex sample by imaging fungal conidiophores (*Entomophthora muscae*) growing on a host fruit fly (*Drosophila melanogaster*) (**Fig. 4d–g**). Conidiophores are polarized fungal outgrowths that extend through the fly cuticle. The electron image showed the fly cuticle and fungal morphology, and the CL image showed multiple nuclei and mitochondrial density within conidiophores. Conidiophores transport their organelles (nuclei and mitochondria) into developing conidia—spherical spores formed at their tips. In the CL image, we observed many conidiophores that had ejected their conidia and did not contain detectable nuclei or mitochondria (see arrows in **Fig. 4d,e**). We note that in preparing both HEK293T cells and fungi-infected fruit flies for CL imaging, we used standard fluorescence labeling protocols and dye concentrations, which demonstrated that established labeling methods for fluorescence microscopy can be directly translated to CL imaging. We also note that in these experiments, structural features separated by tens of micrometers in height remained in focus due to the large depth of field provided by electron beam excitation. Overall, these results confirmed that dye-based CL imaging can combine molecular and structural information within a single imaging modality, effectively bridging electron and fluorescence microscopy.

**Figure 4:**
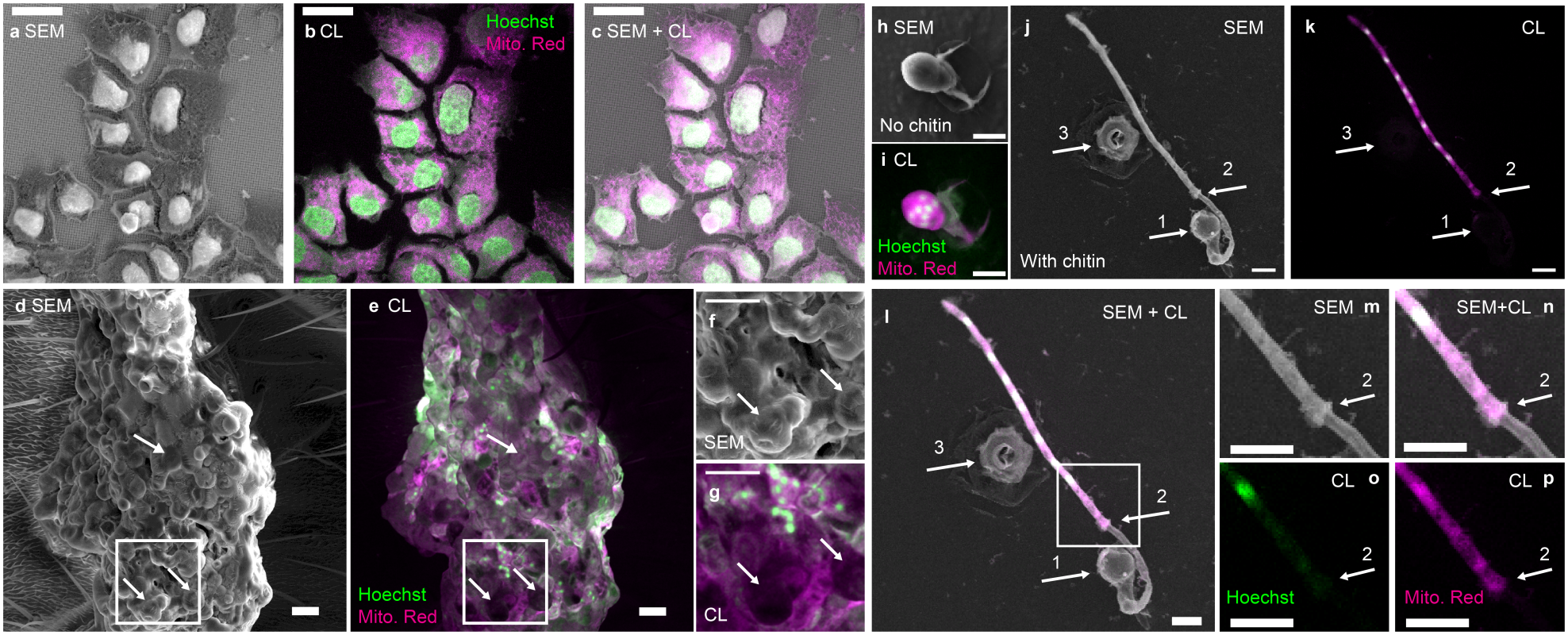
Multicolor cathodoluminescence imaging of dye-labeled biological samples. a,b) SEM and multicolor CL images, respectively, of mammalian HEK293T cells grown on a nanogrid substrate. Cells were labeled with Hoechst for CL imaging of nuclei and MitoTracker Red (Mito. Red) for CL imaging of mitochondria. **c)** Merged SEM and CL image from a and b. **d,e)** SEM and multicolor CL images, respectively, of fungal conidiophores on a *E. muscae*-infected fruit fly. The nuclei and mitochondria of conidiophores were labeled with Hoechst and MitoTracker Red, respectively. Arrows point to conidiophores that have already discharged their conidia containing nuclei and mitochondria. **f,g)** Zoomed-in SEM and CL images of the region marked in d,e. **h,i)** SEM and multicolor CL images of an intact conidium before germination. The nuclei and mitochondria in the conidium were labeled with Hoechst and MitoTracker Red, respectively. **j,k)** SEM and multicolor CL images of two conidia after germination induced by an extract from adult flies. Arrow 1 points to a germinating conidium, arrow 2 points to a septum within the germ tube, and arrow 3 points to the remains of a conidium that formed a secondary conidium and fired a second time. **l)** Multicolor EM image obtained by overlaying SEM and CL images from j and k. **m,n)** Zoomed-in SEM and multicolor EM images of the region marked in l. **o,p)** Zoomed-in CL images of the region marked in l that were used to generate the multicolor EM image in n. **Scale bars**: a–g) 20 µm, h–p) 10 µm. **Pixel intensity scaling**: b) Hoechst: 0–115 photons, Mito. Red: 0–35 photons; e,g) Hoechst: 20–100 photons, Mito. Red: 0–150 photons; i) Hoechst: 3–507 photons, Mito. Red: 145–3400 photons; k) Hoechst: 0–150 photons, Mito. Red: 0–200 photons; o) 0–100 photons; p) 0–200 photons. In a,d SEM images are shown on a logarithmic intensity scale for clarity.

Next, we used CL imaging to investigate changes in cellular organization during germination of *E. muscae* conidia. We collected conidia discharged from fungus-infected flies onto silicon wafers. In a non-germinated conidium, the CL image showed multiple nuclei and distribution of mitochondria throughout the cytoplasm, whereas SEM captured the overall conidial morphology (**Fig. 4h,i**). To induce germination, we exposed conidia to a filter-sterilized extract from adult flies, meant to mimic contact with the fly. SEM and CL images of a representative germinating conidium showed substantial ultramorphological and subcellular reorganization during this process (**Fig. 4j–p**, arrow 1). SEM image showed a germ tube extending from the conidial body, while CL image showed nuclei and mitochondria within the tube. In addition, CL image suggested the presence of an internal septum (**Fig. 4j–p**, arrow 2) that restricted the backward movement of cellular contents within the germ tube toward the conidial body (**Fig. 4m–p**). This compartmentalization was not apparent from the topography of the germ tube visualized solely with SEM. However, it is consistent with the long-standing proposal that mechanical force contributes to cuticle penetration, and may reflect a mechanism for sustaining the turgor pressure that could generate this force.^38^ In the same SEM image, we also observed the remains of a conidium that had landed on the silicon substrate, but likely formed a secondary conidium and fired again (**Fig. 4j–p**, arrow 3). CL imaging showed that no nuclei or mitochondria remained in the material left behind. These results demonstrate how CL and electron imaging provide complementary molecular and structural information that neither tehcnique can deliver by itself, and how these distinct signals can be directly combined to resolve subcellular organization.

## Discussion

In summary, we established organic small-molecule fluorescent dyes as molecular probes for CL-based multicolor EM by answering fundamental questions regarding their behavior under free-electron excitation. We determined the sensitivity of dye-based CL imaging by calculating the photon budgets and characterizing the electrobleaching kinetics of common fluorescent dyes. Building on these findings, we demonstrated sub-diffraction limit CL imaging by leveraging the nanoscale excitation of the electron beam. We also extended CL contrast to multicolor imaging, demonstrating that spectrally distinct dyes can be reliably distinguished at nanoscale resolution. Finally, using standard fluorescence-labeling protocols, we combined molecular information from CL with structural information from electron imaging in mammalian cells and fungus-infected fruit flies, and used it to probe germination of fungal conidia.

Our work provides a foundation for integrating CL with a variety of EM workflows for simultaneous molecular and ultrastructural imaging. In this study, we demonstrated CL imaging of intact, i.e., unsectioned and unmilled, biological samples. In these samples, the electron-scattering signal originated near the surface, whereas the CL signal originated from the entire electron interaction volume (**SI Fig. 17**). An important next step will be to combine our CL-based approach with volume EM methods, including sectioning or focused ion beam (FIB) milling of resin-embedded or vitrified biological samples.^39^ Resin-based workflows will require dyes that retain CL through EM preparation. To this end, fluorophores resistant to heavy-metal staining or sample preparation protocols that preserve fluorescence could provide a useful starting point.^40–44^ Cryo-workflows are an attractive alternative because they could preserve dye luminescence by avoiding heavy-metal staining, and could also improve fluorophore photostability under free electron excitation.^45,46^ Moreover, in cryogenic workflows, molecular information from CL could guide FIB milling by helping to identify regions of interest with nanoscale precision for subsequent in-situ cryo-electron microscopy and tomography.

Future work will identify dye properties that determine CL brightness to design brighter cathodophores, extend CL imaging to fluorescent proteins, and amplify CL by recruiting multiple fluorophores to individual biomolecule.^47,48^ CL does not require fluorophores with specialized photophysical properties such as photoswitching, blinking, photoactivation or photoconversion, which broadens the range of fluorescent dyes that could be used as cathodophores. Together, these developments would enable multicolor electron microscopy of cells and tissues with molecular and ultrastructural context. Applications across biology can be envisioned, ranging in scale from visualizing multiple types of individual proteins in the context of cellular membranes to identifying cell types in volumetric reconstructions of organs.

## Methods

### CL imaging setup and acquisition

CL measurements were performed using a custom-modified scanning electron microscope (SEM), ZEISS SUPRA 55VP. CL from the sample was collected by a parabolic mirror installed inside the vacuum chamber of the SEM. The mirror had a focal length of 1 mm and an effective working distance of 1 mm. A 500 µm aperture above the focal point of the mirror allowed the electron beam to pass through the mirror and excite the sample. Collected CL was collimated by the parabolic mirror and was transmitted out of the vacuum chamber through a anti-reflection coated fused silica window (Thorlabs, VPW42-A). CL was then spectrally separated using two dichroic mirrors (Semrock AF560-Di01-25×36 and Semrock FF624-Di01-25×36), which resulted in three spectral bands corresponding to wavelengths below 560 nm, 560–624 nm, and above 624 nm. Light in these spectral bands was focused onto photo-multiplier tubes (Hamamatsu, H7421-40) using 30-mm-focal-length lenses (Thorlabs, AC254-030-A-ML).

CL images were acquired using custom LabVIEW software, which synchronized electron beam scanning, signal collection over three PMTs, and electron detection with the Everhart-Thornley detector using the National Instruments PXIe-6368 data acquisition card. For imaging, first, a region of interest was identified by navigating the sample using ZEISS SmartSEM software. Once the region was identified, the scan control was transferred to LabVIEW using the ‘External Scan’ mode of the SEM.

### Spectral measurements setup and analysis

For spectroscopic measurements, CL was directed towards a spectrometer consisting of a diffraction grating (Thorlabs, GT13-03) to spectrally disperse CL, which was then imaged onto an sCMOS camera (Hamamatsu, ORCA-Fusion BT) using a lens with a focal length of 100 mm (Thorlabs, AC254-100-A-ML). Spectra were obtained by plotting the pixel intensity in the first diffraction order as a function of distance from the center of the zeroth-order image.

To reduce the effect of the mirror-induced aberrations, the spectral images were deconvolved using the zeroth-order image as the point-spread function that captured system-dependent aberrations. Deconvolution was performed in MATLAB using the Richardson-Lucy algorithm with 10 iterations, chosen visually to minimize the spatial spread of the zeroth-order without noise amplification.

The spectra of dyes were measured by loading the dyes into 1-µm-diameter polystyrene beads. The dyes used were Coumarin102 (Millipore Sigma 546151-100MG), Atto425 (Atto-Tec AD 425-31), BODIPY-FL (MedChem Express 146616-66-2), JF549 (Tocris Bioscience 6147), Rhodamine B (Thermo Fisher Scientific A13572.18), Rhodamine 6G (Sigma-Aldrich 83697), Cy3 (Lumiprobe 110C0), Cy5 (Lumiprobe 23020), Mitotracker Red CMXRos (Thermo Fisher Scientific M46752). Measurements were performed at a beam energy of 8 keV and a working distance of 6.1 mm. The auto-CL contribution from polystyrene was subtracted using spectra of control beads (beads without dye) of the same size. The dye spectrum was calculated as *I_total_* = *I_dye_* + *c* × *I_control_*, where *I_total_* is the measured spectrum of dye-loaded beads, *I_control_* is the spectrum of control beads, *I_dye_* is the spectrum of the dye, and *c* is a scaling factor for auto-CL. The scaling factor *c* was determined by approximating the dye contribution to the spectrum of dye-loaded beads, *I_total_*, with a Gaussian function. The Gaussian fit was used only to determine *c*, and the spectra in Fig. 1 were obtained by subtracting the scaled control spectrum from the spectrum of dye-loaded beads.

The optical spectra shown in Fig. 1h were measured using a confocal microscope (Zeiss LSM 880) with a spectral bin width of 8.9 nm. Excitation laser wavelengths were selected to match the excitation spectra of the respective dyes.

### Photon budget measurements

To determine the photon budgets presented in Fig. 1k, polystyrene beads of 1 µm diameter were loaded with the dye of interest. CL images were acquired with a pixel dwell time of 10 µs, and 100 sequential frames were captured. Acquiring multiple frames with a short dwell time, rather than a single frame with an equivalent total dwell time, allowed correction for drift during image acquisition. The auto-CL from beads was measured using polystyrene beads of 1 µm diameter containing no dye. Atto 425 and Coumarin 102 were detected in spectral bands of wavelengths below 560 nm and 560-624 nm; Cy3, Rhodamine B, Rhodamine 6G, JF549, Mitotracker Red were detected in spectral bands of wavelengths 560-624 and above 624; Bodipy was detected in the spectral band of wavelengths below 560 nm and 6560-624 nm; Cy5 was detected in the spectra band of wavelength above 624 nm. The pixel size for these experiments was 200 nm. Imaging was performed with a beam energy of 6 keV, 6.3 mm working distance and ∼17,000 incident electrons per pixel per frame (270 pA current).

For the measurements presented in Fig. 1i, polystyrene beads with diameters of 100, 200, 500, and 1000 nm were loaded with Coumarin 102. Control beads of the same diameters containing no dye were used to determine the background auto-CL. Imaging was performed with a beam energy of 6 keV and a working distance 6.3 mm for 1 µm and 500 nm diameter beads. For smaller beads imaging was done with a beam energy of 4 keV and a working distance of 6.5 mm. The pixel sizes for these experiments were 30, 40, 100, and 200 nm for polystyrene beads with diameters of 100, 200, 500, and 1000 nm respectively. The number of incident electrons per pixel per frame were ∼12,000 (200 pA beam current) and ∼17,000 (270 pA beam current) for 4 keV and 6 keV respectively.

Photon-budget estimation involved two steps: (1) determining the total number of photons detected from each bead and (2) estimating the total number of dye molecules contained within each bead. CL signal in the spectral band corresponding to the emission spectrum of dyes was considered.

#### Photons detected from beads

In each frame, the CL image of each dye-loaded bead in the appropriate spectral bands was fitted with a 2D Gaussian function. The fitted Gaussian amplitude was then plotted as a function of frame number to obtain the temporal signal profile. From this profile, the temporal profile measured from control beads in the same spectral bands was subtracted to obtain the CL of dyes. The resulting decay profile was fitted with a single-exponential decay function. The total photon budget of the dye within beads was then calculated as 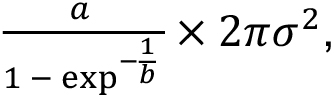 where *a* is the amplitude of the fitted 2D Gaussian function, *σ* is its standard deviation, and *b* is the decay time constant in frames, obtained from the single-exponential fit to the amplitude.

#### Number of dye molecules within beads

The concentration of a dye in polystyrene beads was determined by comparing its fluorescence brightness within beads to the calibration curve of fluorescence intensity vs. dye concentration in water with an assumption that polystyrene beads acted as a ‘container’ for dyes without impacting their brightness. Specifically, the fluorescence signal, *F_bead_*, from dye-loaded beads was determined on a confocal microscope. *F_bead_* corresponded to the peak amplitude of the fitted 2D Gaussian functions (i.e. the center of the bead) to the fluorescence images of 1-µm-diameter beads. For sub-micron-sized beads *F_bead_* was measured from a concentrated bead suspension drop-casted onto a glass surface to get a sample thickness greater than the instrument’s confocal volume.

Afterwards, *F_bead_*, for a given dye was converted to concentration, *C_d_*, using its brightness vs. concentration curve. Here we assumed that the number of dye molecules within beads didn’t change when the beads were dried for CL-SEM imaging. The number of dye molecules within a bead (*N_d_*) was calculated as: 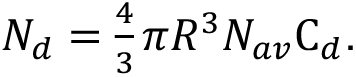 *R* is the radius of polystyrene beads and *N_av_* is Avogadro’s constant.

#### Photon budget determination

Finally, the photon budget of each dye was calculated as the ratio of the total number of photons emitted by a dye-loaded bead to the total number of dye molecules contained within that bead. For this analysis, the electron-beam energy was chosen to ensure excitation throughout the full bead volume. A beam energy of 6 keV was used for 1 µm and 500 nm diameter beads, whereas 4 keV was used for beads with diameters of 200, and 100 nm.

### Bleaching analysis

For the bleaching analysis presented in Fig. 1l, 1-µm-diameter polystyrene beads (C37483) were loaded with the dye of interest. For each bead, 100 sequential frames were acquired with a pixel dwell time of 10 µs. The measured CL signal contained contributions from both the dye and bead auto-CL. Auto-CL was characterized separately using control 1-µm-diameter polystyrene beads with no dye. Imaging was done with a beam energy of 6 keV and ∼17,000 incident electrons per pixel per frame (270 pA current).

For each frame, the CL image of the bead was fitted with a 2D Gaussian function. The fitted Gaussian amplitude was plotted as a function of frame number to obtain the temporal signal profile. The corresponding temporal profile measured from control beads was subtracted to obtain the CL signal from the dye, which was then fit with a single-exponential function to obtain the characteristic decay time constant, *τ*.

At the 6 keV beam energy used for these measurements, the electron interaction depth was comparable to the bead diameter. Consequently, within each acquired frame, the same dye molecules could be excited repeatedly as the beam scanned across the bead. To account for this repeated excitation, the fitted decay constant was scaled by the number of times the bead was scanned. This number was calculated as the area of the bead image obtained from the 2D Gaussian fit. The reported bleaching time constant was therefore calculated as *τ* × 2*πσ*^2^, where *σ* is the standard deviation of the fitted 2D Gaussian in pixels.

### Preparation of dye-loaded polystyrene beads

Dyes were loaded into polystyrene beads using a combined swelling-diffusion (CSD) method based on^30,31^. Briefly, 20 µL of 4 % w/v polystyrene beads (Thermo Fisher Scientific C37483 (1 µm diameter), C37481 (500 nm diameter), C37480 (200 nm diameter), C37479 (100 nm diameter)) were mixed with 20 µL double-distilled water, and 40 µL Pluronic F-127 (Thermo Fisher Scientific, P6867). A mixture of 40 µL Tetrahydrofuran (Thermo Fisher Scientific, 109-99-9) and 10 mM of dye in DMSO was added to the polystyrene bead solution in a dropwise manner. Tetrahydrofuran swelled the beads and allowed the dye to diffuse into them. The solution was then gently vortexed and agitated for 30 minutes at room temperature. Afterwards,10 mL of water was added to shrink the beads back to their original size. Excess dyes and organic solvents were removed by washing the sample 5 times with water using 100 KDa MWCO filters (Millipore Sigma UFC910008). These beads were used in measurements presented in Fig. 1 and Fig. 3a–i.

### Multicolor CL imaging of 1 µm dye-loaded beads

The multicolor CL images shown in Fig. 3a-i were performed with Atto425, Rhodamine B, and Cy5 loaded 1 µm polystyrene beads. 2 µL of aqueous bead suspension of each dye were mixed, added to a Si wafer, and air-dried at room temperature. Si wafers were washed with 70% ethanol and plasma cleaned before adding the beads on them. CL imaging was performed at a beam energy of 6 keV, working distance 6.3 mm, ∼17,000 incident electrons per pixel per frame (270 pA beam current), pixel size of 90 nm, pixel dwell time of 10 µs per frame and summed over 1 frame. The CL signal was collected in three spectral bands, 458–560 nm, 560–614 nm, and above 624 nm, obtained using two dichroic mirrors (Semrock AF560-Di01-25×36 and Semrock FF624-Di01-25×36) and two emission filters (Semrock BLP01-458R-25 and Semrock FF01-582/64-25).

### CL imaging of 100 nm and 175 nm beads

For the sub-diffraction-limit imaging shown in Fig. 2, 100-nm TetraSpeck beads (Thermo Fisher Scientific, T7284) were used. For the multicolor imaging shown in Fig. 3j–r, 175-nm beads with three distinct emission spectra (Thermo Fisher Scientific, P7220) were used. For both experiments, 4 µL of the aqueous bead suspension was added to a Si wafer (P-type, Ted Pella 16015) and air-dried at room temperature. Si wafers were washed with 70% ethanol and plasma cleaned before adding the beads on them. Samples were first imaged by confocal fluorescence microscopy and subsequently by CL-SEM. These experiments were performed at a beam energy of 4 keV, ∼12,000 incident electrons per pixel per frame (200 pA), pixel sizes of 20 and 40 nm for 100 nm and 175 nm beads respectively, and the pixel dwell time of 10 µs. For Fig. 2 CL signal was summed over 10 frames. CL from beads was collected on a single PMT without any spectral separation.

For Fig. 3j–r CL signal was summed over 1 frame. The CL signal was collected in three spectral bands, 458-560 nm, 560–624 nm, and above 624 nm, obtained using two dichroic mirrors (Semrock AF560-Di01-25×36 and Semrock FF624-Di01-25×36) and one emission filter (Semrock BLP01-458R-25).

### CL imaging of biological samples

In Fig. 4, CL imaging of HEK293T was performed at a beam energy of 4.5 keV, working distance 6.4 mm, and ∼12,000 electrons per pixel per frame (200 pA). For *E. muscae*-infected fruit flies and conidia on Si, imaging was done at beam energies of 12–13 keV, working distance 6 mm, and ∼25,000 electrons per pixel per frame (400 pA). Multiple frames were acquired, each with a dwell time of 10 µs. The total number of acquired frames was selected to maximize the dye signal before bleaching while minimizing the accumulation of background CL. The pixel sizes for imaging HEK293T cells, *E. muscae*-infected fruit flies, and germinating conidia on Si were 225, 290, and 350 nm respectively. The images were collected in three spectral bands, below 560 nm, 560–624 nm, and above 624 nm, using two dichroic mirrors (Semrock AF560-Di01-25×36 and Semrock FF624-Di01-25×36).

### Electron trajectory simulations

For Fig. 1j and Fig. 2a, the electron trajectory simulations were performed in the CASINO software^3^. The simulated trajectories were exported to MATLAB for further analysis and visualization. Polystyrene was modeled as C_8_H_8_ with a density of 1.05 g/cm^3^. For Fig. 1j, 250,000 trajectories were simulated.

### Sample preparation for HEK293T cells

HEK293T cells were cultured in a 1:1 mixture of DMEM and F12 (Corning 45001-052) with 10% fetal bovine serum (Avantor 89510-186) and 1% penicillin/streptomycin (Corning 45000-652) at 37 °C with 5% CO_2_. For CL, the cells were grown on a patterned Si wafer with 1 µm grid lines (Pelcotec G-1, 633-1). The wafers were plasma-cleaned, followed by coating with 0.01% poly-L-lysine (Millipore Sigma P4707). Cells were dissociated using 0.25% trypsin in phosphate buffered saline (PBS), then seeded on plasma-cleaned poly-L-lysine-coated Si wafers. After overnight adhesion, cells were incubated with 1 µM Hoechst 33342 (Thermo Fisher Scientific 62249) and 500 nM Mitotracker Red CMXRos (Thermo Fisher Scientific M46752) for 45 minutes at 37 °C and 5% CO_2_. Cells were washed five times with PBS to remove excess dye and fixed for 15 minutes in PBS containing 4% formaldehyde and 0.2% glutaraldehyde in PBS at pH 7.4. Cells were washed again three times with PBS, followed by washing three-times with MilliQ water. Cells were dehydrated through a graded ethanol series from 50% to 100% ethanol in 10% increments, with 5 min at each concentration. After reaching 100% ethanol, samples were incubated twice in fresh 100% ethanol for 20 min each and then critical-point dried (Tousimis, 931-GL-CD-3). Finally, the samples were sputter-coated (using EMS150T ES) with a 5-nm-thick layer of carbon to minimize charging during CL-SEM imaging.

### Sample preparation for fungus-infected fly

Adult *Drosophila melanogaster,* 0–3 days post eclosure, were infected with *Entomophthora muscae* by placing flies in a vial with 8 sporulating *E. muscae-*infected cadavers embedded, abdomens up, in 5% sucrose agar. After 5-7 days, flies succumbed to infection, and sporulating cadavers were collected for staining approximately 2 hours after fly death. The abdomens were dissected out and placed into a staining solution of 750µM Mitotracker Red CMXRos (Thermo Fisher Scientific M46752) and 20 µM Hoechst 33342 (Thermo Fisher Scientific62249) in PBS for 1 hour at room temperature. In order to ensure the abdomens were fully submerged in the staining solution, a piece of Droso-Plug (Genesee Scientific 49-102) was cut to fit the Eppendorf tube, wrapped in plastic wrap, and pushed into the tube to submerge the samples. After staining, samples were washed 2x with PBS, then fixed overnight at 4 °C in 2.5% formaldehyde/glutaraldehyde in 0.1 M sodium cacodylate buffer (Electron Microscopy Sciences 15949). Samples were then washed twice in PBS, followed by three washes in MilliQ water. The samples were then air-dried. The dried samples were added to Si wafers, which were washed with 70% ethanol and plasma cleaned. Finally, the samples were coated with a 10-nm-thick layer of 80:20 Pt:Pd (using EMS150T S) for CL-SEM imaging.

### Sample preparation for spores on wafers

Sporulating *E.* muscae-infected cadavers were embedded in agar on the lid of a 12-well plate (Corning 353043) and allowed to sporulate overnight onto Si wafers placed into the wells. Si wafers were washed with 70% ethanol and plasma cleaned. For ungerminated spores, 1 mL of a staining solution of 1500 µM Mitotracker Red CMXRos (Thermo Fisher Scientific M46752) and 20 µM Hoechst 33342 (Thermo Fisher Scientific62249) in PBS was added to each well, and the spores were incubated for 1 hour at room temperature. For germinated spores, the plate lid was replaced following overnight sporulation and 1 mL of supplemented Grace’s Insect Media (Thermo Fisher Scientific 11605102) with 5% fetal bovine serum (Thermo Fisher Scientific A5670401) and 0.1 mg/mL carbenicillin (GoldBio C-103-5) was added to each well. Each well received an additional 25 µL of fly extract, which was created by bead-beating 100 adult flies in 500 µL PBS, then filter sterilizing the resulting liquid. Spores were allowed to germinate for 8 hours at room temperature, then the media was removed and replaced with 1 mL of 1.5 mM Mitotracker Red CMXRos and 20 µM Hoechst 33342 in PBS. Germinated spores were stained for 1 hr at room temperature. After staining, both germinated and ungerminated spores were washed twice with PBS, then fixed with 2.5% formaldehyde/glutaraldehyde in 0.1 M sodium cacodylate buffer (Electron Microscopy Sciences 15949) for 15 minutes at room temperature. Samples were washed twice more with PBS, then three times with MilliQ water before being dehydrated as described for HEK293T cells. The samples were then critical-point dried (Tousimis, 931-GL-CD-3) and sputter-coated with a 5-nm-thick layer of 80:20 Pt:Pd (using EMS150T S) to minimize charging during CL-SEM imaging.

## Author Contributions

S.A.R. and M.B.P. conceived the project. S.A.R., D.S.R., and M.B.P. designed experiments, analyzed data, and interpreted the results. S.A.R developed the CL imaging and spectroscopy system and implemented the hardware-software integration. S.A.R developed the imaging and data analysis pipeline for CL imaging and spectroscopy. S.A.R. and D.S.R. performed CL imaging and spectroscopy. D.S.R. optimized the protocol for dye-loaded polystyrene beads and prepared dye-loaded beads. D.S.R and J.B.C. performed HEK293T cell culture. D.S.R. optimized sample labeling and preparation protocols for CL-SEM imaging of cells, and prepared cells for imaging. G.P. performed sample preparation and labeling for *E. muscae*-infected fruit flies and fungal spores on silicon wafers. S.A.R and D.S.R performed critical point drying and coating of samples for SEM imaging. S.A.R and R.D. performed electron trajectory simulations. S.A.R., D.S.R and M.B.P. wrote the manuscript. C. E. supervised the portion of research that involved *E. muscae*. M.B.P. supervised the research.

## Acknowledgements

The authors thank Edward Soucy for help with the hardware-software integration for CL imaging, Abby Curtis for help with sample preparation and James MacArthur for assistance with CL instrumentation. The authors also thank Arvind Srinivasan, Ami Thakrar, Simon Merminod, Daphne-Eleni Archonta, Margaret Doyle and Ethan Garner for useful discussions.

## References

1. de Boer, P., Hoogenboom, J. P. & Giepmans, B. N. G. Correlated light and electron microscopy: ultrastructure lights up! *Nat*. Methods 12, 503–513 (2015).

2. Hauser, M. et al. Correlative Super-Resolution Microscopy: New Dimensions and New Opportunities. Chem. Rev. 117, 7428–7456 (2017).

3. Gaietta, G. et al. Multicolor and electron microscopic imaging of connexin trafficking. Science 296, 503–507 (2002).

4. Grabenbauer, M. et al. Correlative microscopy and electron tomography of GFP through photooxidation. Nat. Methods 2, 857–862 (2005).

5. Mercogliano, C. P. & DeRosier, D. J. Concatenated metallothionein as a clonable gold label for electron microscopy. J. Struct. Biol. 160, 70–82 (2007).

6. Li, J., Wang, Y., Chiu, S.-L. & Cline, H. T. Membrane targeted horseradish peroxidase as a marker for correlative fluorescence and electron microscopy studies. Front. Neural Circuits 4, 6 (2010).

7. Shu, X. et al. A genetically encoded tag for correlated light and electron microscopy of intact cells, tissues, and organisms. PLoS Biol. 9, e1001041 (2011).

8. Ellisman, M. H., Deerinck, T. J., Shu, X. & Sosinsky, G. E. Picking faces out of a crowd: genetic labels for identification of proteins in correlated light and electron microscopy imaging. Methods Cell Biol. 111, 139–155 (2012).

9. Martell, J. D. et al. Engineered ascorbate peroxidase as a genetically encoded reporter for electron microscopy. Nat. Biotechnol. 30, 1143–1148 (2012).

10. Clarke, N. I. & Royle, S. J. FerriTag is a new genetically-encoded inducible tag for correlative light-electron microscopy. Nat. Commun. 9, 2604 (2018).

11. Hainfeld, J. F. & Furuya, F. R. A 1.4-nm gold cluster covalently attached to antibodies improves immunolabeling. J. Histochem. Cytochem. 40, 177–184 (1992).

12. Giepmans, B. N. G., Deerinck, T. J., Smarr, B. L., Jones, Y. Z. & Ellisman, M. H. Correlated light and electron microscopic imaging of multiple endogenous proteins using Quantum dots. Nat. Methods 2, 743–749 (2005).

13. Silvester, E. et al. DNA origami signposts for identifying proteins on cell membranes by electron cryotomography. Cell 184, 1110–1121.e16 (2021).

14. Fung, H. K. H. et al. Genetically encoded multimeric tags for subcellular protein localization in cryo-EM. Nat. Methods 20, 1900–1908 (2023).

15. Sigmund, F. et al. Genetically encoded barcodes for correlative volume electron microscopy. Nat. Biotechnol. 41, 1734–1745 (2023).

16. Young, L. N. et al. ExoSloNano: multimodal nanogold labels for identification of macromolecules in live cells and cryo-electron tomograms. Nat. Methods 23, 131–142 (2026).

17. García de Abajo, F. J. Optical excitations in electron microscopy. Rev. Mod. Phys. 82, 209–275 (2010).

18. Pease, R. F. & Hayes, T. L. Scanning electron microscopy of biological material. Nature 210, 1049 (1966).

19. Hayes, T. L. & Pease, R. F. The scanning electron microscope: principles and applications in biology and medicine. Adv. Biol. Med. Phys. 12, 85–137 (1968).

20. De Mets, M. & Lagasse, A. An investigation of some organic chemicals as cathodoluminescent dyes using the scanning electron microscope. J. Microsc. 94, 151–156 (1971).

21. Soni, S. L., Kalnins, V. I. & Haggis, G. H. Localisation of caps on mouse B lymphocytes by scanning electron microscopy. Nature 255, 717–719 (1975).

22. Barnett, W. A., Wise, M. L. & Jones, E. C. Cathodoluminescence of biological molecules, macromolecules and cells. J. Microsc. 105, 299–303 (1975).

23. Fisher, P. J., Wessels, W. S., Dietz, A. B. & Prendergast, F. G. Enhanced biological cathodoluminescence. Opt. Commun. 281, 1901–1908 (2008).

24. Keevend, K., Coenen, T. & Herrmann, I. K. Correlative cathodoluminescence electron microscopy bioimaging: towards single protein labelling with ultrastructural context. Nanoscale 12, 15588–15603 (2020).

25. De Mets, M., Howlett, K. J. & Yoffe, A. D. Cathodoluminescence spectra of organic compounds. J. Microsc. 102, 125–142 (1974).

26. Schnermann, M. J. & Lavis, L. D. Rejuvenating old fluorophores with new chemistry. Curr. Opin. Chem. Biol. 75, 102335 (2023).

27. Lavis, L. D. & Raines, R. T. Bright building blocks for chemical biology. ACS Chem. Biol. 9, 855–866 (2014).

28. Dempsey, G. T., Vaughan, J. C., Chen, K. H., Bates, M. & Zhuang, X. Evaluation of fluorophores for optimal performance in localization-based super-resolution imaging. Nat. Methods 8, 1027–1036 (2011).

29. Lavis, L. D. & Raines, R. T. Bright ideas for chemical biology. ACS Chem. Biol. 3, 142–155 (2008).

30. Lee, J.-H., Gomez, I. J., Sitterle, V. B. & Meredith, J. C. Dye-labeled polystyrene latex microspheres prepared via a combined swelling-diffusion technique. J. Colloid Interface Sci. 363, 137–144 (2011).

31. Chen, C. et al. Multiplexed live-cell profiling with Raman probes. Nat. Commun. 12, 3405 (2021).

32. Srinivasa Raja, A., de Boer, P., Giepmans, B. N. G. & Hoogenboom, J. P. Electron-beam induced luminescence and bleaching in polymer resins and embedded biomaterial. Macromol. Biosci. 21, e2100192 (2021).

33. Kumar, D., Brill, J. W. & Todd Hastings, J. Enhanced patterned fluorescence from polystyrene through focused electron beam irradiation under various gases. Nanotechnology 36, 385301 (2025).

34. Everhart, T. E. & Hoff, P. H. Determination of kilovolt electron energy dissipation vs penetration distance in solid materials. J. Appl. Phys. 42, 5837–5846 (1971).

35. K Kanaya & S Okayama. Penetration and energy-loss theory of electrons in solid targets. J. Phys. D Appl. Phys. 5, 43–58 (1972).

36. Abdul Rehman, S., et al. Multicolor cathodoluminescence imaging of single lanthanide nanoparticles. Nat. Commun. 16, 1–13 (2025).

37. Ebel, S., Mortensen, N. A. & Morozov, S. Substrate-assisted cathodoluminescence. Npj Nanophoton. 3, (2026).

38. Brobyn, P. J. & Wilding, N. Invasive and developmental processes of Entomophthora muscae infecting houseflies (Musca domestica). Trans. Br. Mycol. Soc. 80, 1–8 (1983).

39. Kopek, B. G. et al. Diverse protocols for correlative super-resolution fluorescence imaging and electron microscopy of chemically fixed samples. Nat. Protoc. 12, 916–946 (2017).

40. Tanida, I., Yamaguchi, J., Suzuki, C., Kakuta, S. & Uchiyama, Y. Application of immuno-and affinity labeling with fluorescent dyes to in-resin CLEM of Epon-embedded cells. Heliyon 9, e17394 (2023).

41. Franzkoch, R., et al. Rapid in-EPON CLEM for everyone: Combining fast and efficient labeling of self-labeling enzyme tags with EM-resistant Janelia Fluor dyes. bioRxiv (2023) doi:10.1101/2023.11.04.565612.

42. Müller, A. et al. A global approach for quantitative super resolution and electron microscopy on cryo and epoxy sections using self-labeling protein tags. Sci. Rep. 7, 23 (2017).

43. Perkovic, M. et al. Correlative light-and electron microscopy with chemical tags. J. Struct. Biol. 186, 205–213 (2014).

44. Kim, D. et al. Correlative stochastic optical reconstruction microscopy and electron microscopy. PLoS One 10, e0124581 (2015).

45. Li, W., Stein, S. C., Gregor, I. & Enderlein, J. Ultra-stable and versatile widefield cryo-fluorescence microscope for single-molecule localization with sub-nanometer accuracy. Opt. Express 23, 3770–3783 (2015).

46. Hoffman, D. P. et al. Correlative three-dimensional super-resolution and block-face electron microscopy of whole vitreously frozen cells. Science 367, (2020).

47. Tanenbaum, M. E., Gilbert, L. A., Qi, L. S., Weissman, J. S. & Vale, R. D. A protein-tagging system for signal amplification in gene expression and fluorescence imaging. Cell 159, 635–646 (2014).

48. Viswanathan, S. et al. High-performance probes for light and electron microscopy. Nat. Methods 12, 568–576 (2015).

49. Drouin, D. et al. CASINO V2.42: a fast and easy-to-use modeling tool for scanning electron microscopy and microanalysis users. Scanning 29, 92–101 (2007).

