## Supplementary Information for "Multicolor Electron Microscopy via Molecular Cathodoluminescence"

[†]Corresponding author: maxim_prigozhin@harvard.edu

### Table of Contents


Supplementary note 1. CL imaging and spectroscopy setup ... 3

Supplementary note 2. CL image acquisition ... 4

Supplementary note 3. Determining CL spectra from spectral images ... 4

Supplementary note 4. Determining photon budgets of dyes ... 7

Supplementary note 5. Impact of sample thickness on interaction volume ... 11

Supplementary note 6. Impact of pixel size on CL imaging ... 11

Supplementary note 7. Electrobleaching lifetime and CL brightness of dyes ... 13

Supplementary note 8. Impact of beam energy on CL ... 13

Supplementary note 9. Correlation between CL and fluorescence from dyes ... 16

Supplementary note 10. Determining the number of dye molecules required for detection ... 16

Supplementary note 11. Size comparison in SEM and CL images ... 17

Supplementary note 12. Auto-CL from mammalian cells ... 18

Supplementary note 13. Mitochondrial distribution in fungal conidia ... 19

#### Supplementary note 1. CL imaging and spectroscopy setup

Cathodoluminescence (CL) measurements were performed using a custom-modified scanning electron microscope (SEM), ZEISS SUPRA 55VP. A schematic of the setup is shown in **Supplementary Figure 1**. CL from the sample was collected by a parabolic mirror, which was installed inside the vacuum chamber of the SEM. The mirror’s position was precisely controlled using a five-axis piezo stage system (Attocube). The mirror had a focal length of 1 mm. The mirror had a collection solid angle of $\approx 1.34\pi$ steradians corresponding to an equivalent numerical aperture (NA) of 0.94 for a circular collection cone in vacuum. The effective working distance of the mirror, i.e., the distance between its bottom flat surface and the sample was 1 mm. A 500 μm aperture drilled precisely above the focal point of the mirror allowed the electron beam to pass through the mirror and excite the sample. The mirror was custom-manufactured by B-Con Engineering using diamond turning.

The collimated light after the parabolic mirror was transmitted out of the vacuum chamber through a glass window (Thorlabs, VPW42-A). The light was then directed either to a spectrometer for CL spectroscopy or to photomultiplier tubes (PMTs) for multicolor CL imaging. This CL setup has also been used in our previous work.[1]

<u>CL imaging:</u> For CL imaging, the CL was spectrally separated using dichroic mirrors into wavelength bands corresponding to the emission spectra of dyes in the sample. The spectrally separated light was focused onto PMTs (Hamamatsu, H7421-40) using 30-mm-focal-length lenses (Thorlabs, AC254-030-A-ML). Additional optical filters could be placed before the PMTs to closely match the collection band to the emission spectra of dyes.

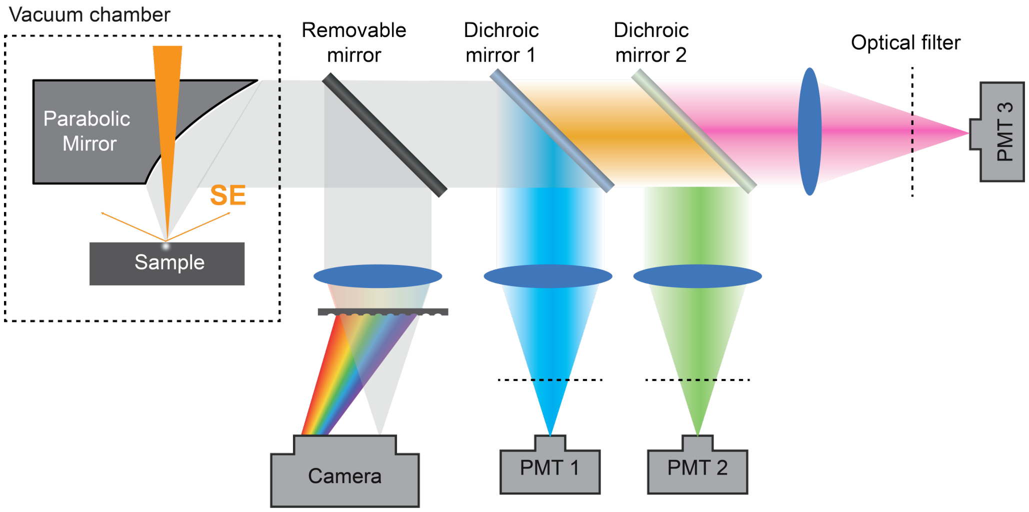


**Supplementary Figure 1: Schematic of the CL imaging and spectroscopy system.** A parabolic mirror was used to collect CL from the sample. The mirror was installed between the pole piece of the SEM and the sample. A 500-μm-diameter aperture in the mirror allowed the electron beam to pass through and excite the sample. The mirror collimated the collected CL and directed it out of the vacuum chamber. CL was then spectrally separated using dichroic mirrors and optical filters, and then focused onto PMTs. Each PMT detected light over a distinct spectral channel for multicolor imaging. For CL spectral measurements, a removable mirror was inserted in the emission path to direct the CL toward a spectrometer consisting of a diffraction grating and an sCMOS camera.

<u>CL spectroscopy:</u> For spectroscopic measurements, a removable mirror was inserted into the emission path to direct the collected CL towards the spectrometer. The spectrometer consisted of a diffraction grating (Thorlabs, GT13-03) that spectrally dispersed CL onto an sCMOS camera (Hamamatsu, ORCA-Fusion BT). A lens with the focal length of 100 mm (Thorlabs, AC254-100-A-ML), placed before the grating, focused the spectrally dispersed CL onto the camera (see **Supplementary Figure 1**).

#### Supplementary note 2. CL image acquisition

<u>CL imaging:</u> For CL imaging, a custom software was written in LabVIEW to synchronize: (1) electron-beam scanning, (2) CL collection over three PMTs, and (3) electron detection over the Everhart–Thornley detector (ETD) of the SEM. The software communicated with the SEM and the detectors via a data-acquisition card (National Instruments, PXIe-6368). For imaging, first, a region of interest was identified by navigating the sample using the ZEISS SmartSEM software. Once the region was identified, the scan control was transferred to LabVIEW using the ‘External Scan’ mode of the SEM.

To minimize electrobleaching of dyes, the sample navigation was done at a large pixel size. SEM parameters (wobble, focus, and astigmatism) were adjusted away from the region of interest, but sufficiently close that the adjustments remained applicable. The goal was to identify the region of interest and optimize imaging parameters while minimizing the damage to dyes before imaging. The desired pixel size was then set by increasing the magnification in the External Scan mode before image acquisition.

<u>CL spectroscopy:</u> For CL spectroscopy, the region of interest was identified using the same procedure described for CL imaging. After the region was identified, the magnification was adjusted to obtain the required scan area. For spectral measurements in Fig. 1h, the scan area contained multiple, approximately 10–20, 1-µm-diameter dye-loaded beads. Spectral images of this area were then acquired using Hamamatsu HCImage software. During acquisition, the region of interest was repeatedly scanned with the electron beam. Therefore, the acquired spectrum was the average spectrum of the scanned region.

#### Supplementary note 3. Determining CL spectra from spectral images

The spectral information was contained in the first diffraction order of the grating. Spectra were obtained by plotting the intensity of pixels in the first diffraction order as a function of distance from the center of the zeroth order.

<u>Aberration correction for spectral analysis:</u> Imaging away from the focal point of a parabolic mirror could introduce aberrations.[2] In our setup, even small displacements (a few microns) from the focal point resulted in substantial aberrations and deteriorated the emission point spread function (PSF). **Supplementary Figure 2a** and **Supplementary Figure 2b** show the spatially varying PSF obtained by imaging a bright cathodoluminescent sample at different lateral displacements from the focal point of the mirror.

These aberrations did not impact CL imaging because the CL signal over the entire PSF was summed by the PMTs. The size of the aberrated PSF and its lateral displacement during

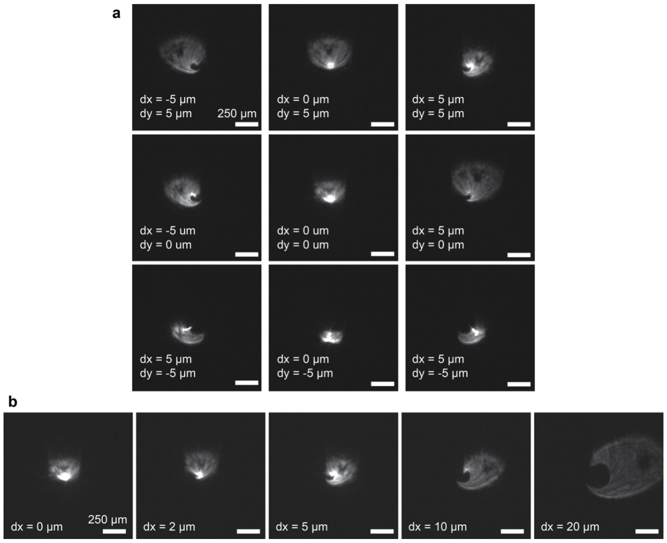


**Supplementary Figure 2: Aberrations of our parabolic mirror.** (a) Spatially varying PSF of our CL imaging system measured using a brigth cathodoluminescent sample at different displacements from the focal point of the parabolic mirror. Displacements along the x- and y-axes are denoted by *dx* and *dy*, respectively. (b) The PSF at different displacements along the x-axis. Scale bars represent distances in the image plane.

beam scanning determined the field of view of our CL system. For our parabolic mirror with a focal length of 1 mm, the tube lens with a focal length of 30 mm, and PMTs with a detection area diameter of 5 mm, we had a field of view of ~300 µm, as discussed in our previous work.[1]

However, CL spectroscopy involved directly imaging the point-spread function of our CL imaging system. Therefore, the mirror-induced aberrations could impact the spectral measurements. To reduce the effect of aberrations, the spectral images were deconvolved using the zeroth-order image. The zeroth order was an undispersed image of the region of interest and contained information about system-dependent aberrations. Deconvolution reduced the spatial spread of the spectra, as shown in **Supplementary Figure 3**. Deconvolution was done using the Richardson–Lucy algorithm in MATLAB with 10 iterations.

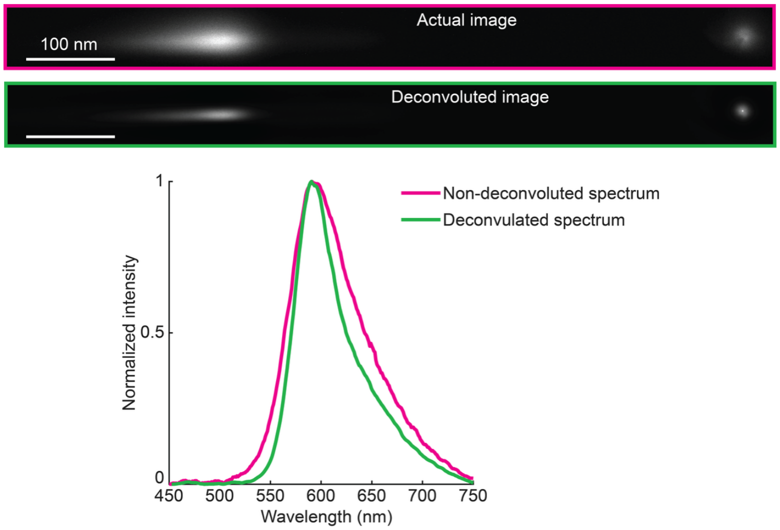


**Supplementary Figure 3: Impact of deconvolution on CL spectrum.** The spectrum is of Rhodamine B dye.

<u>Subtracting background CL from spectra of dye-loaded beads:</u> CL spectra of the dyes were measured using dye-loaded polystyrene beads. However, the spectra of dye-loaded beads contained contributions from both CL of the dye being measured and auto-CL of polystyrene. To subtract the auto-CL contribution, control polystyrene beads (beads without dye) of the same size were used. The spectrum of these beads was then scaled and subtracted from the spectrum of the dye-loaded beads. Therefore, the spectrum of a dye was given as

$$I_{dye} = I_{total} - c \times I_{control}, \tag{1}$$

where $I_{total}$ is the spectrum of dye-loaded beads, $I_{dye}$ is the spectrum of the dye, $I_{control}$ is the spectrum of control beads of the same size but without a dye, and $c$ is a scaling constant for auto-CL. To determine $c$, the dye contribution was approximated by a Gaussian function of the form: $I_{dye} = a \times exp^{-\frac{(x-x_0)^2}{2\sigma^2}}$. Where $x_0$ is the peak position of the fitted Gaussian function, $\sigma$ is its standard deviation, and $a$ is its amplitude. Then, $I_{total}$ was fitted in MATLAB *lsqcurvefit* function using experimentally measured control spectrum, i.e., $I_{control}$, as a vector, and Gaussian approximation of the dye spectrum. The Gaussian fit was used only to determine the scaling

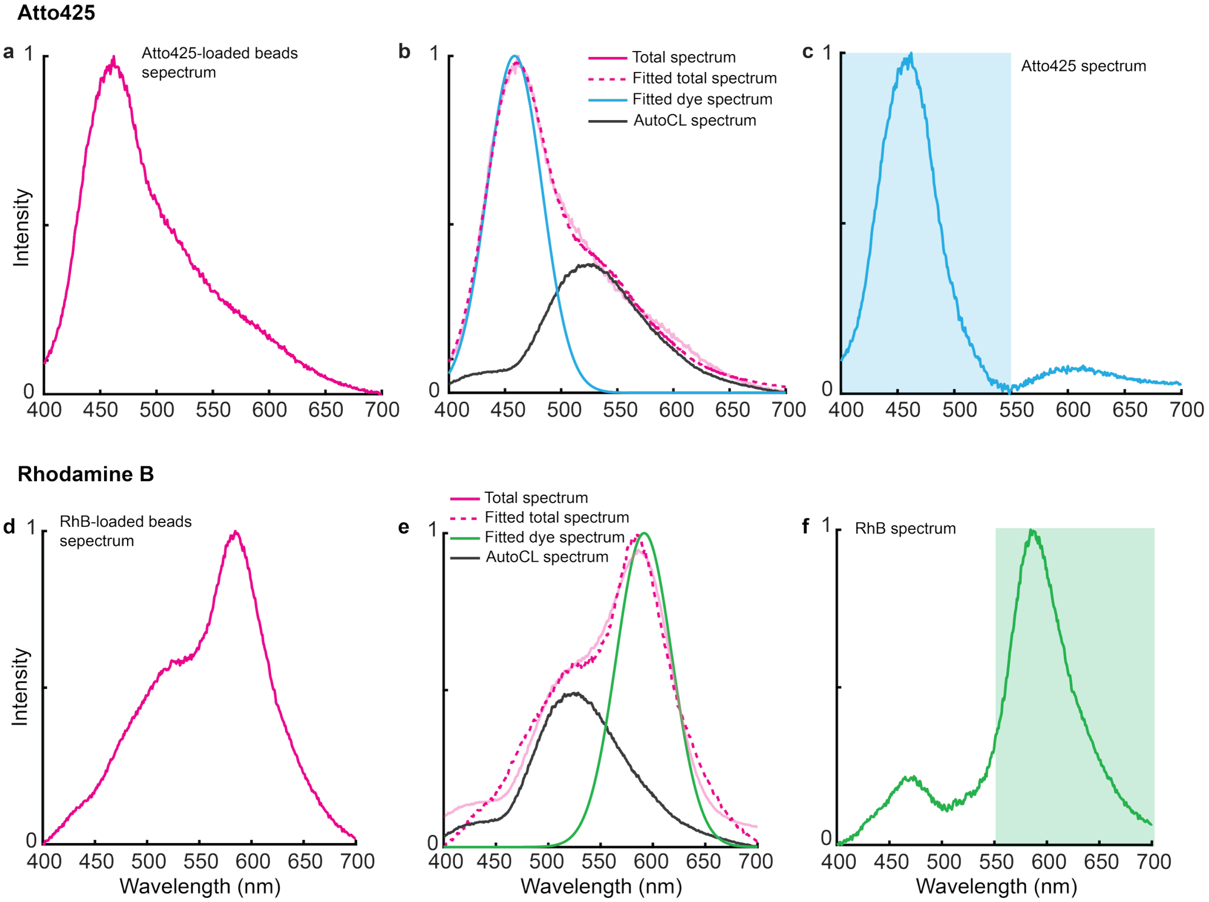



**Supplementary Figure 4: Subtraction of polystyrene auto-CL from dye-loaded bead spectra**. (a,d) Measured CL spectra of dye-loaded beads containing Atto 425 and Rhodamine B, respectively. (b,e) Fits to the spectra shown in a and d. The dotted line shows the total fit, consisting of the sum of the spectrum of the dye, modeled as a Gaussian function, and the spectrum of control beads. (c,f) Spectrum of the dye obtained by subtracting the control spectra from the spectra of dye-loaded beads. Shaded regions indicate the spectral bands used to collect CL from the dyes during CL imaging.

factor, *c*, for the control spectrum. The dye spectra reported in Fig. 1 were not the fitted Gaussian functions. Instead, they were obtained from the measured spectra by subtracting the control spectrum according to Eq. 1 (see **Supplementary Figure 4**).

It is important to note that the auto-CL of polystyrene changed with electron exposure. This change was both in the intensity as well as the spectral profile of auto-CL over time. Consequently, if the spectra of control and dye-loaded beads had different electron exposures, the control spectrum did not precisely correspond to the auto-CL contribution in the spectrum of a dye-loaded bead. Therefore, subtraction of the scaled control spectrum could leave small residual spectral features in the measured dye spectrum (**Supplementary Figure 4e,f)**.

This difference in the spectral profile did not significantly impact CL imaging because CL from each dye was collected only within the spectral region corresponding to its main emission peak, which also aligned with its fluorescence emission spectrum. In addition, when quantifying detected photons of dyes within these spectral bands, the temporal evolution of both CL from dyes and auto-CL was considered (see **Supplementary Figure 10**). These steps helped ensure that CL signal from dyes was correctly identified and separated from the auto-CL.

#### Supplementary note 4. Determining photon budgets of dyes

The photon budget of dyes corresponded to the total number of photons detected from a dye molecule before it electrobleached. It was measured using dye-loaded polystyrene beads of 1 μm diameter. The beads were imaged with an electron beam energy of 6 keV, as it excited approximately the entire volume of beads.

To determine the scaling of CL signal as a function of the number of dye molecules as shown in Fig. 1i, Coumarin 102 dye was loaded into beads of different sizes: 100 nm, 200 nm, 500 nm, and 1 μm. For 100 nm and 200 nm beads, imaging was done at 4 keV.

The photon budget estimation involved two steps:

1: Determining the total number of photons detected from a bead

2: Determining the total number of dye molecules within the bead.

<u>Determining the total number of photons detected from a bead:</u> For each bead, a series of frames was acquired using a pixel dwell time of 10 μs. Acquiring multiple frames with a short dwell time, rather than a single frame with an equivalent total dwell time, allowed us to correct for any drift during image acquisition.[1] In each frame, the CL image of each bead was fitted to a two-dimensional (2D) Gaussian function of the form

$$G(x,y) = A\,\mathrm{e}^{-\frac{(x-x_0)^2+(y-y_0)^2}{2\sigma^2}}, \tag{1}$$

where $A$ is the amplitude, $\sigma$ is the standard deviation and $(x_0,y_0)$ is the center of the 2D Gaussian function. In a frame, the total number of photons from a bead was calculated as the area under the fitted Gaussian function i.e., $2A\pi\sigma^2$. Since the bead size didn’t change during acquisition, $\sigma$ was calculated as the average of 10 consecutive CL images. This averaging helped reduce the error in the estimation of $\sigma$.

The photons collected from a bead did not directly correspond to the CL from dyes because of the auto-CL from beads. This auto-CL increased with electron exposure as shown in **Supplementary Figure 5**. The auto-CL was initially low, so the initial frames contained a major contribution from dyes within beads. It was in the later frames that the auto-CL mainly impacted the photon budget measurements. We used polystyrene beads without the dye to determine the auto-CL. Consequently, the CL signal from a bead was modeled as a sum of the signal from the dye and auto-CL as

$$A(t) = A_0 e^{-\frac{t}{b}} + c\, B(t), \tag{2}$$

where $A_0$ is the amplitude of the CL from dyes in the first imaged frame, $b$ is the decay lifetime of the dye in units of frames and $B(t)$ is the CL from the control or non-emitting beads. Factor $c$ accounted for any variations in the auto-CL amongst beads, which could be due to differences in bead sizes or densities after dye-loading or non-uniform CL collection efficiency over the field of view. Finally, the total number of photons detected from a bead was calculated as:

$$N_{photons} = \frac{A_0}{1 - e^{-\frac{1}{b}}}\, 2\pi\sigma^2, \tag{3}$$

where the first term corresponds to summed CL at the center of the bead integrated over the entire bleaching time. The term $2\pi\sigma^2$ corresponds to the area of the 2D Gaussian function fitted to the CL image of the bead. Therefore, Eq. 3 determines the total number of detected photons from a bead above its auto-CL.

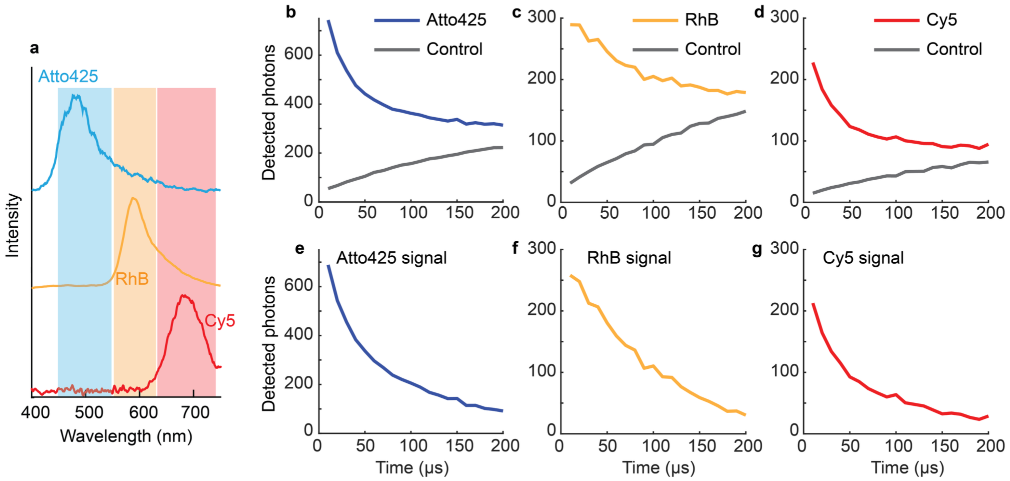


**Supplementary Figure 5: Temporal profiles of dye-loaded and control polystyrene beads** (a) CL spectra of three fluorescent dyes loaded into 1-µm-diameter polystyrene beads. The shaded regions show the spectral ranges over which CL was collected for each dye. (b) Temporal CL profiles of dye-loaded and control beads. Control beads were 1-µm-diameter polystyrene beads without the dye. CL from both dye-loaded and control beads were measured in the spectral channels shown in a.

<u>Determining the number of dye molecules within beads:</u> The concentration of a dye in polystyrene beads was determined by comparing its fluorescence brightness within beads to the calibration curve of fluorescence intensity versus dye concentration in water (**Supplementary Figure 6**). The fluorescence measurements were performed on a confocal fluorescence microscope (Zeiss LSM 880) using an air objective with the NA of 0.8. Here, we assumed that polystyrene beads acted as an inert container for dyes without impacting their brightness.

The fluorescence signal, $F_{bead}$ was measured from the dye-loaded beads. The fluorescence imaging conditions i.e., the laser power, detector gain, and the collection spectral band were kept identical to the experiments with dyes in water. **Supplementary Figure 7** and **Supplementary Figure 8** shows the $F_{bead}$ values for dye-loaded beads of diameter 1 μm and submicron sizes respectively. For beads with a diameter of 1 μm, $F_{bead}$ was measured as the peak amplitude of the fitted 2D Gaussian functions (i.e. the center of the bead) to the fluorescence images of beads. $F_{bead}$ from multiple beads was averaged to reduce the uncertainty. For submicron-sized beads, $F_{bead}$ was measured by drop-casting a concentrated bead suspension onto a glass surface to get a sample thickness greater than the instrument’s confocal volume.

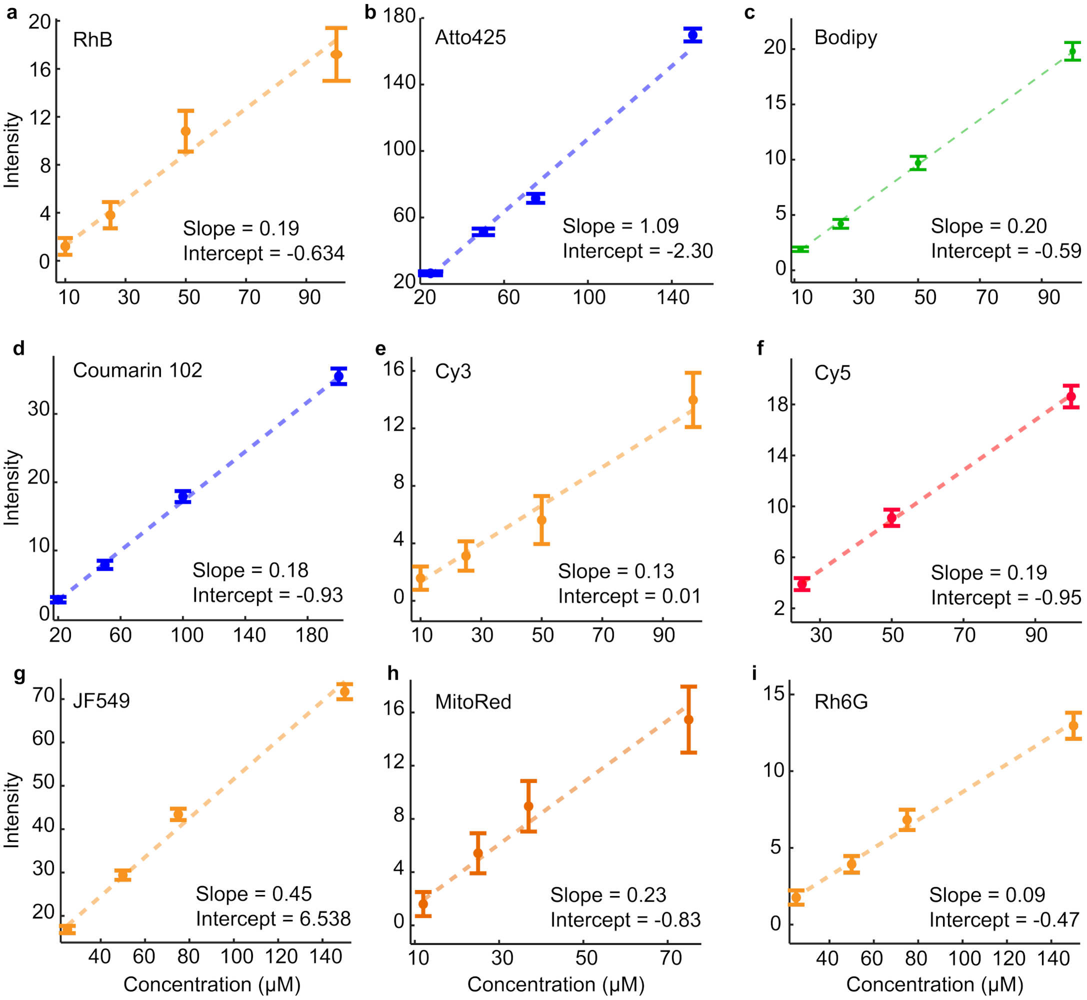


**Supplementary Figure 6: Fluorescence intensity as a function of dye concentration**.

Next, $F_{bead}$ for a given dye was converted to concentration, $C_d$, using the linear fit to the brightness versus concentration curve (**Supplementary Figure 6**).

$$F_{bead} = m\mathrm{C}_d + c \tag{4}$$

where *m*, is the slope and *c* is the intercept of the fit. Here, we assumed that the number of dye molecules within beads did not change when the beads were dried for SEM imaging. Finally, the total number of molecules in a bead ($N_d$) was calculated as

$$N_d = \frac{4}{3}\pi R^3 N_{av}\mathrm{C}_d, \tag{5}$$

where *R* is the radius of polystyrene beads, $N_{av}$ is Avogadro’s constant, and $C_d$ is the concentration of the dye within beads.

**Supplementary Figure 7** and **Supplementary Figure 8** show concentrations and the number of dye molecules in Coumarin 102-loaded beads of different sizes (used in Fig. 1i); and the same for beads with different dyes (used in Fig. 1k).

Determining the number of photons per dye molecule: Finally, the number of photons detected per dye molecule was calculated as the ratio of the total number of photons (Eq. 3) and the number of dye molecules in each bead (Eq. 5).

| Bead diameter (nm) | Fluorscence intensity, $F_{bead}$ | Concentration, $C_d$ (µM) | Number of molecules, $N_d$ |
|---|---|---|---|
| **100** | 202.7 | 1131.1 | 356 |
| **200** | 153.7 | 859.2 | 2,167 |
| **500** | 145.5 | 813.7 | 32,059 |
| **1000** | 157.1 | 877.9 | 276,714 |

**Supplementary Figure 7: Calibration of polystyrene beads of different sizes containing Coumarin 102 dye**

| Dye | Fluorescence from beads in water, $F_{bead}$ | Fluorescence from beads dried | Concentration, $C_d$ (µM) | Number of dye molecules, $N_d$ |
|---|---|---|---|---|
| **Coumarin 102** | 157.09 | 246.05 | 877.9 | 276,714 |
| **Atto 425** | 61.07 | 117.2 | 57.8 | 18,218 |
| **Bodipy-Fl** | 105.2 | 208.5 | 528.9 | 166,711 |
| **Rhodamine B** | 24.3 | 116.9 | 130.7 | 41,197 |
| **Rhodamine 6G** | 9.8 | 63.6 | 112.7 | 35,523 |
| **JF549** | 61.6 | 182.2 | 122.3 | 38,549 |
| **Cy3** | 20.7 | 122.4 | 156.1 | 49,203 |
| **Cy5** | 14.6 | 91.2 | 79.2 | 24,964 |
| **Mito. Red CMXRos** | 101.7 | 234.5 | 441.1 | 139,027 |

**Supplementary Figure 8: Calibration of polystyrene beads with different dyes**

#### Supplementary note 5. Impact of sample thickness on interaction volume

**Supplementary Figure 9** shows how the dimensions of the electron-sample interaction volume varied with the sample thickness. We performed electron trajectory simulations for a sample with different thicknesses of a polystyrene layer on Si at a beam energy of 4 keV. We determined the dimensions of the interaction volume within polystyrene, which increased with the layer thickness. In thin layers, the interaction volume was smaller than the diffraction limit of light (**Supplementary Figure 9b,c**). The lateral width of the interaction volume was ~75 nm in both 50 and 100 nm layers of polystyrene. The axial extent of the interaction volume was determined by polystyrene layer thickness. It was this localized interaction volume that enabled sub-diffraction-limit CL imaging in thin samples.

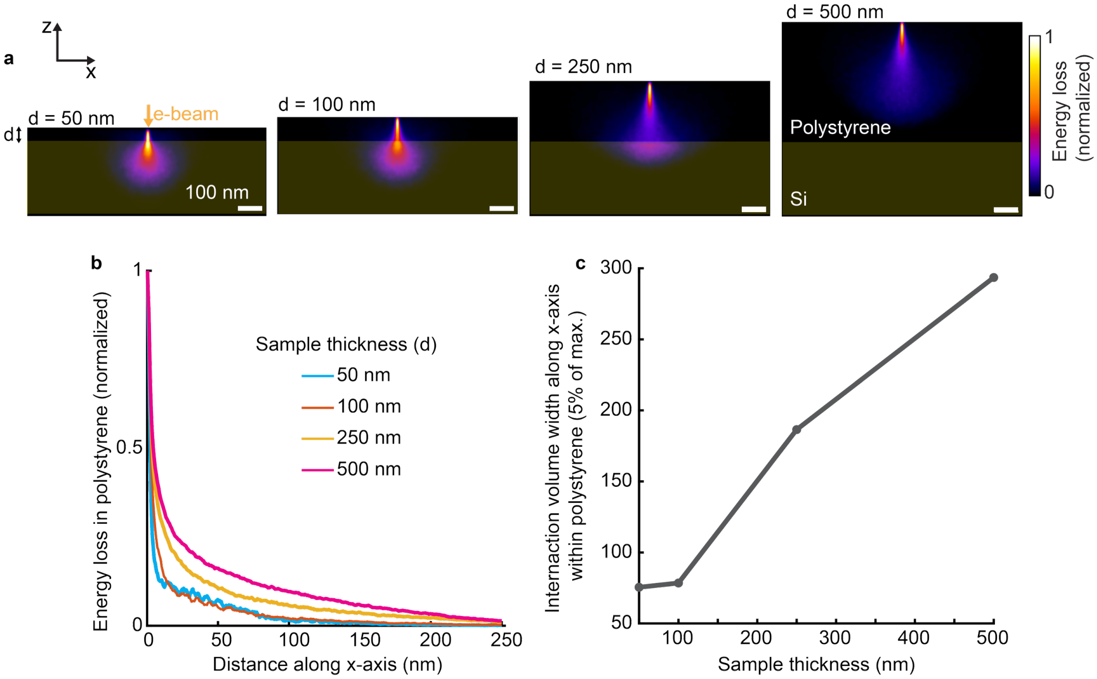



**Supplementary Figure 9: Impact of sample thickness on the interaction volume**. (a) 2D histogram of simulated electron energy loss in a sample consisting of a polystyrene layer on a Si substrate. (b) Lateral energy loss within the polystyrene layer. (c) Lateral extent of the interaction volume as a function of polystyrene layer thickness. The lateral extent was defined as the distance from the electron-sample interaction point to the position where it decreased to 5% of its maximum value.

#### Supplementary note 6. Impact of pixel size on CL imaging

Although the electron beam was only a few nanometers in diameter at the focus, electrons interacted with the sample over a substantially larger region. When the pixel size was smaller than the lateral extent of the interaction volume, the same region of the sample was excited repeatedly as shown in **Supplementary Figure 10a,d,g,j**. The figure shows the simulated interaction volume for a pixel size of 500 nm, 250 nm, 100 nm and 50 nm, respectively, when imaging polystyrene with a beam energy of 4 keV.

As the pixel size decreased, the effective electron exposure of the sample increased for a given pixel dwell time. Consequently, the dyes bleached more rapidly, and the temporal evolution of the auto-CL accelerated as shown in **Supplementary Figure 10b,e,h,k**. These experiments

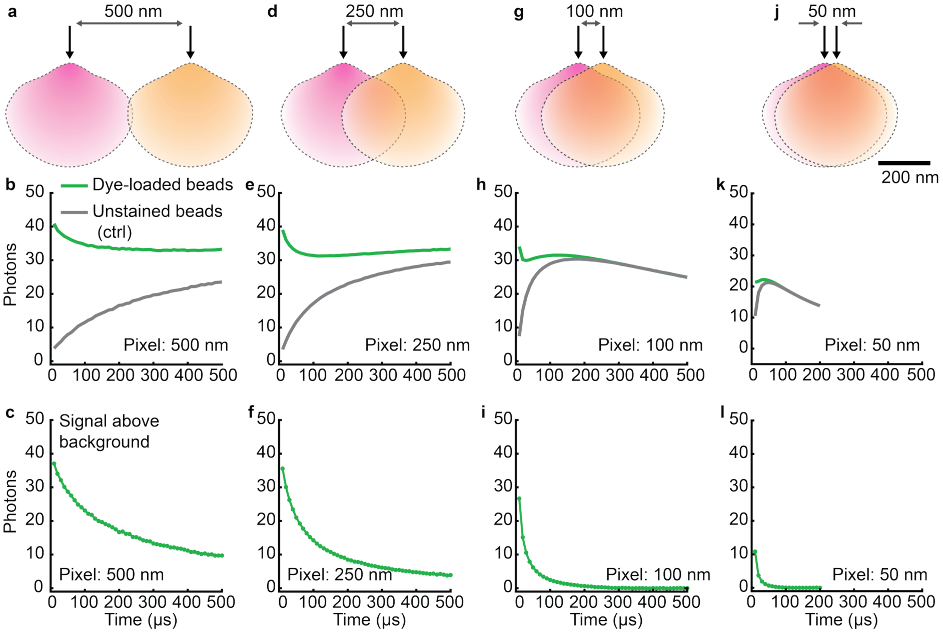


**Supplementary Figure 10: Impact of pixel size on CL from dyes and auto-CL.** (a, d, g, j) Simulated electron–sample interaction volumes for pixel sizes of 500 nm, 250 nm, 100 nm, and 50 nm, respectively. Dotted lines show the outline of the interaction volume, corresponding to ~97% drop in the electron density compared to the point of beam–sample interaction. (b, e, h, k) CL collected from dye-loaded polystyrene beads and control beads of 6 µm diameter at 4 keV beam energy. (c, f, i, l) Signal after auto-CL subtraction, corresponding to CL of the dye within beads. CL signal was collected over the 500–550 nm spectral band using a bandpass filter (Chroma Technology Corp. ET525/50m).

were performed using dye-loaded beads (6 µm, InSpeck Green microspheres, loaded with 100% relative dye concentration) and control beads (6 µm, InSpeck Green microspheres, loaded with 0% relative dye concentration). The figure shows that the auto-CL signal initially increased, approached a plateau, and finally decreased with electron exposure. For different pixel sizes, we therefore sampled different extents of the same electron-exposure-dependent auto-CL curve. At a pixel size of 500 nm, the effective electron exposure was lower, and we only observed the initial increase in auto-CL over the acquisition time. Conversely, for pixel sizes of 100 nm and 50 nm,

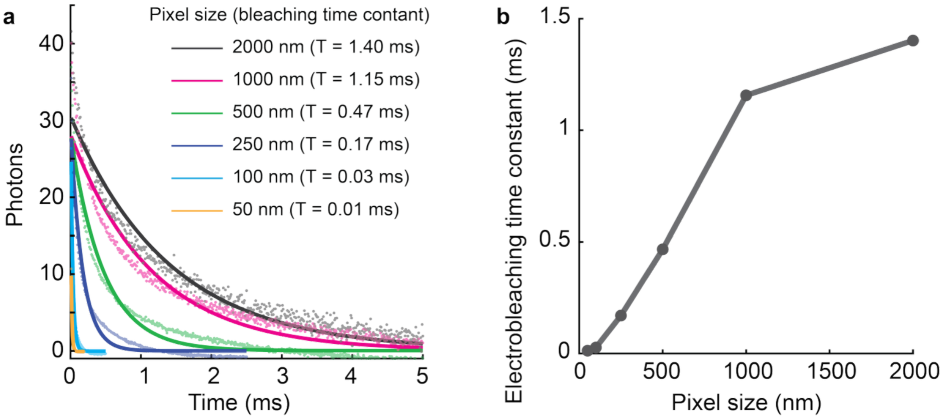


**Supplementary Figure 11: Electrobleaching time constant as a function of pixel size.** (a) Electrobleaching profiles of dye-loaded beads of 6 µm diameter for different pixel sizes. (b) Electrobleaching time constant as a function of pixel size.

the higher effective electron exposure resulted in the observation of the full progression of the signal—the increase, the plateau, and the subsequent decrease.

**Supplementary Figure 11** shows the electrobleaching lifetime as a function of pixel size for these dye-loaded beads excited with a beam energy of 4 keV. The electrobleaching time decreased significantly for smaller pixel sizes. It changed from 2224.2 µs for a pixel size of 2000 nm to 10.6 µs for a pixel size of 50 nm. Moreover, the electrobleaching time was similar for pixel sizes of 1000 and 2000 nm, suggesting minimal overlap between the interaction volumes at such large pixel sizes.

#### Supplementary note 7. Electrobleaching lifetime and CL brightness of dyes

Since different dyes had different photon budgets, we asked if the stability of the dyes under the electron beam could explain this difference. We analyzed the electrobleaching profiles of the images obtained for the photon budget measurements performed with different dye-loaded polystyrene beads of 1-µm-diameter (Figure 1k). We found no correlation between electrobleaching lifetimes and CL signal (**Supplementary Figure 12**)**.** These results suggested that differences in stability to the electron beam did not account for the variation in the CL brightness of dyes.

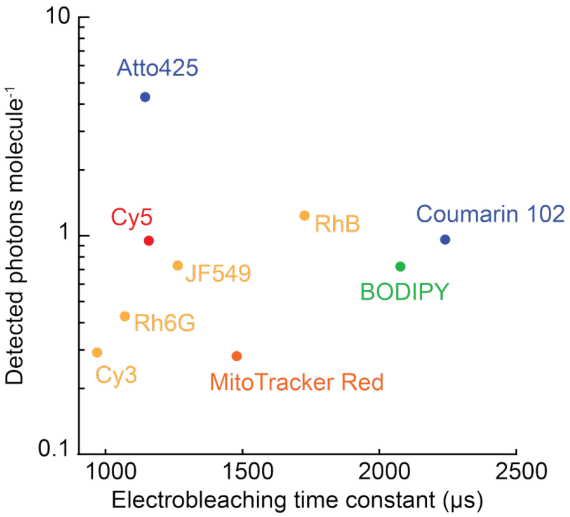


**Supplementary Figure 12: Photon budget of dyes as a function of the electrobleaching time constant.** The photon budget was defined as the total number of photons detected per dye molecule before electrobleaching.

#### Supplementary note 8. Impact of beam energy on CL

<u>Cathodoluminescent samples whose thickness was larger than the electron interaction volume dimensions</u>: To test the impact of beam energy on the brightness of samples where the electron interaction volume was entirely within the cathodoluminescent sample, we imaged 6 µm polystyrene beads (InSpeck green microspheres, loaded with 100% relative dye concentration) at different electron-beam energies. **Supplementary Figure 13a** shows the simulated spatial

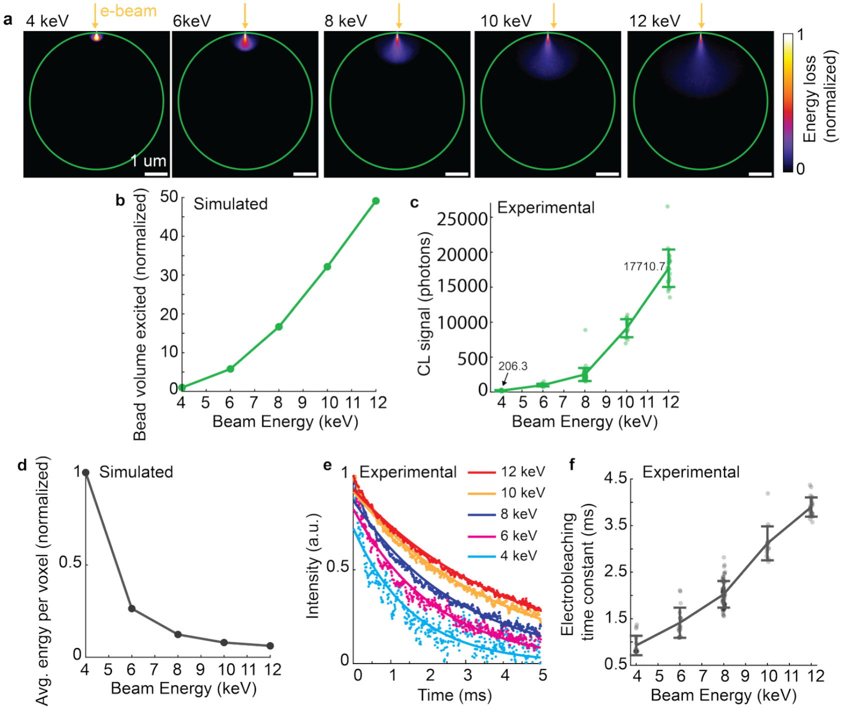


**Supplementary Figure 13: Impact of electron-beam energy on CL from samples larger than the interaction volume.** (a) 2D histograms of simulated electron energy loss within dye-loaded polystyrene beads of 6 µm diameter. (b) Simulated bead volume excited by the electron beam as a function of beam energy. (c) CL measured from dye-loaded beads as a function of beam energy. The beads had a diameter of 6 µm. The similar trends in b and c show that the CL scaled with the volume of the bead excited by the beam i.e., the interaction volume. (d) Simulated average energy deposited within the bead across voxels of dimensions 15 x 15 x 15 $nm^3$. Only voxels with non-zero deposited energy were considered. (e) Temporal CL profiles of dyes at different beam energies. (f) Bleaching time constant as a function of beam energy. The CL signals were collected over the 530–560 nm spectral band using a bandpass filter (Chroma Technology Corp. AT545/30m).

distribution of electron-energy loss within a bead, obtained from electron-trajectory simulations in the CASINO software.[5] As the beam energy increased, the electron interaction volume within the bead also increased (**Supplementary Figure 13b)**. The excited volume increased by ~50-fold as the beam energy increased from 4 to 12 keV. The exact magnitude of this increase depended on the criterion used to define the excited volume: the number of simulated trajectories, voxel dimensions and the cut-off threshold chosen to select voxels where electrons deposited energy. For the analysis in **Supplementary Figure 13**, we simulated 30,000 trajectories, selected a voxel size of 15 x 15 x 15 $nm^3$, and kept all the voxels within which non-zero energy was deposited. Although the thresholding parameters affected the exact scaling, the simulations generally showed that the interaction volume increased significantly with beam energy, and the scaling could be approximated by a power-law dependence, $E^n$, with $n$ ranging from 3.5 to 4.5 depending on the thresholding criterion. The CL signal from the beads also increased significantly with beam energy. The total detected signal increased from an average of 206.3 photons at 4 keV to 17,710.7 photons at 12 keV, corresponding to a ~86-fold increase in CL.

Although the interaction volume increased with beam energy, the energy deposited locally per unit volume decreased as the electrons spread over a larger region of the bead. **Supplementary Figure 13d** shows the average energy loss within each simulated voxel across the bead (only voxels with non-zero energy loss were considered). The local energy loss decreased by approximately tenfold as the beam energy increased from 4 to 12 keV. Based on this lower local energy deposition at higher beam energies, we expected relatively slower bleaching of dyes. Indeed, the bleaching time constant increased from 0.9 ms at 4 keV to 3.9 ms at 12 keV (**Supplementary Figure 13e,f**).

Together, these results demonstrate that the total CL signal depended on the electron interaction volume, as it determined the total number of dye molecules excited by the electron-beam. Moreover, the bleaching time constant of dyes depended on the local energy deposited within the interaction volume.

Cathodoluminescent samples whose thickness was smaller than the electron interaction volume dimensions: Next, we examined the effect of beam energy on CL from a cathodoluminescent object that did not fully contain the electron interaction volume. Here we imaged 500 nm dye-loaded beads (ThermoFisher Scientific T7284) with different beam energies. **Supplementary Figure 14a** shows electron trajectory simulations for different beam energies for a 500 nm polystyrene bead on Si substrate. For beam energies greater than 4 keV, increasing the beam energy resulted in increasing amount of energy loss in Si. Consequently, the interaction volume within the bead first increased and then decreased with increasing beam energy, as shown in **Supplementary Figure 14b**. In our CL measurements the CL signal followed a similar trend as the interaction volume within dye-loaded beads (**Supplementary Figure 14c**). It is important to note that, in these CL measurements, the interaction volumes of neighboring pixels overlapped, particularly at beam energies where the interaction volume was comparable to the bead size. This overlap could have resulted in repeated electron excitation of the same regions, leading to increased dye bleaching and potentially affecting the measured CL signal.

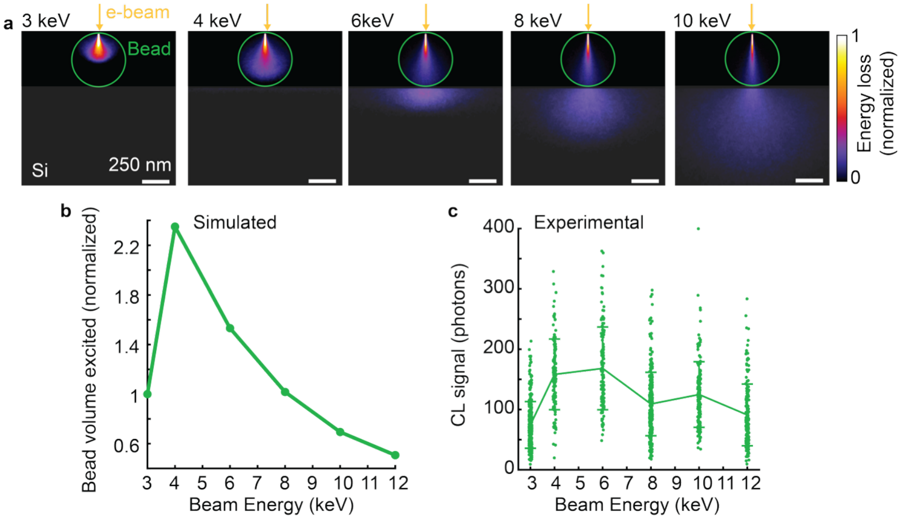


**Supplementary Figure 14: Impact of electron-beam energy on CL from cathodoluminescent samples thinner than the interaction volume.** (a) 2D histograms of simulated electron energy loss within polystyrene beads with a diameter of 500 nm. (b) Simulated bead volume excited by the electron beam as a function of beam energy. (c) CL measured from 500-nm-diameter dye-loaded beads as a function of beam energy. The CL signals were collected over 560-614 nm wavelength emission window using a 582/64 nm bandpass filter (Semrock FF01-582/64-25).

Overall**, Supplementary Figure 13** and **Supplementary Figure 14** showed that CL for a given material depended on the volume of the material excited by the electron beam.

#### Supplementary note 9. Correlation between CL and fluorescence from dyes

We asked whether the detected CL signal for dye-loaded beads (Figure 1k) correlated with the expected fluorescence brightness of the dyes. We determined the molecular fluorescence brightness as the product of the molar extinction coefficient and the fluorescence quantum yield. We observed no correlation between predicted fluorescence brightness and CL brightness of dyes (**Supplementary Figure 15**). **Supplementary Figure 8** showed that fluorescence brightness of dyes within beads differed when the beads were in water versus dried. Because CL imaging was done on dried beads, the molecular fluorescence brightness was corrected using the ratio of bead brightness after drying to that in water.

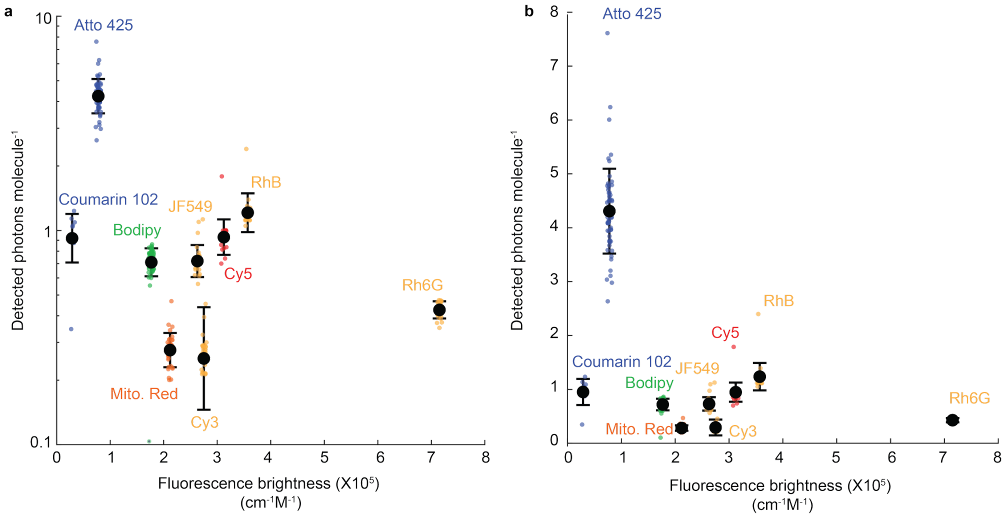


**Supplementary Figure 15: Detected photon budget from dyes as a function of their molecular fluorescence brightness.** (a) The detected photons molecule$^{-1}$ are shown on a logarithmic scale. (b) The detected photons molecule$^{-1}$ are shown on a linear scale. The fluorescence brightness was defined as the product of the molar extinction coefficient and the fluorescence quantum yield.

#### Supplementary note 10. Determining the number of dye molecules required for detection

For a given dye, the number of molecules required for detection depended not only on the dye’s photon budget (Figure 1k), but also on the background level. This dependence impacted sensitivity estimation because the auto-CL background increased with electron exposure. **Supplementary Figure 16** shows the required number of dye molecules as a function of background typically observed in biological samples, for the three brightest dyes. We assumed that the background followed a Poisson distribution and defined detection as an SNR of 5.

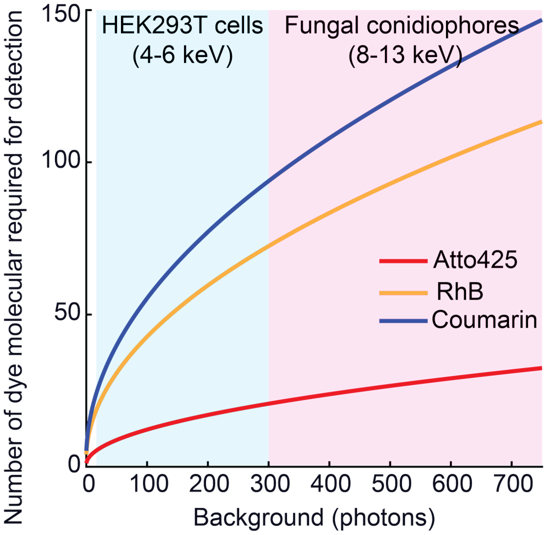



**Supplementary Figure 16: Effect of auto-CL on detection sensitivity.** Calculations assumed Poisson-distributed background and an SNR of 5 for detection. Shaded regions show typical auto-CL in our experiments with mammalian HEK293T cells at beam energies of 4–6 keV and in fungal conidiophores at beam energies of 8–13 keV.

#### Supplementary note 11. Size comparison in SEM and CL images

Figure 2 showed that the same bead could have different apparent sizes in SEM and CL images, with the bead appearing larger in the SEM image (SE2 secondary electrons collected with the ETD). We attributed this difference in the apparent size to the difference in the spatial origins of the two signals. Although both SEM and CL originated from the electron interaction volume, the detected secondary electron signal primarily originated close to the sample surface (a few nanometers), whereas CL could originate throughout the electron interaction volume.

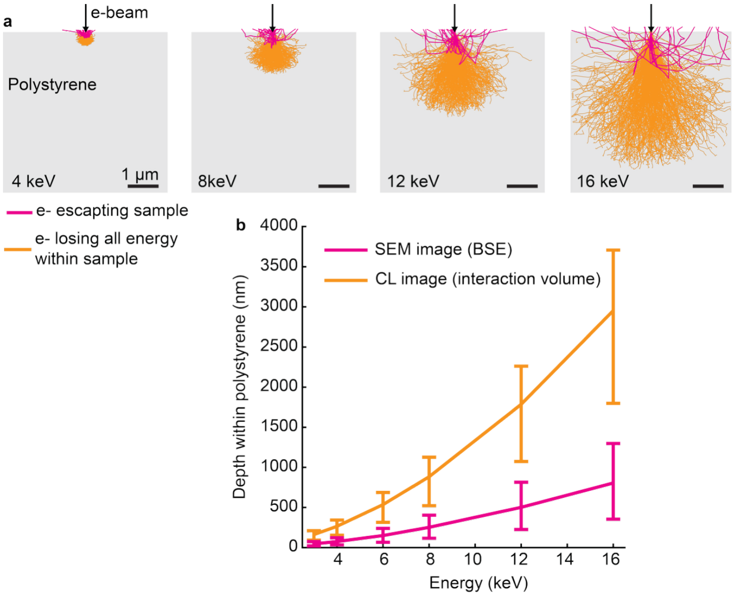



**Supplementary Figure 17: Spatial origins of CL and SEM signals.** (a) Simulated electron trajectories within polystyrene at different beam energies. Magenta trajectories indicate electrons that escaped the sample as backscattered electrons. Yellow trajectories show all electrons that lost all their energy within the sample. (b) Depths from which backscattered electrons and CL originated as a function of beam energy.

**Supplementary Figure 17** shows this difference in the origin of electron and CL signals. At a beam energy of 4 keV, scattered primary beam electrons contributing to the SEM signal originated from depths of up to ~75 nm, whereas the electron interaction volume extended to a depth of ~265 nm within the sample. At 12 keV, these depths increased to ~500 nm and ~1800 nm, respectively. Importantly, these values referred to the backscattered electrons, whereas secondary electrons generated within the sample have a much smaller escape depth, typically a few nanometers.[6] **Supplementary Figure 18** shows simulated SEM and CL images of a 100 nm bead. The simulated SEM image was obtained from equal contributions of the secondary-electron and backscattered-electron coefficients in CASINO, whereas the CL image was obtained by the energy absorbed within the bead. As expected, the simulated bead appeared larger in the SEM image than in the CL image, which confirmed that the differences in signal-generation and detection mechanisms could lead to different apparent object sizes in SEM and CL images.

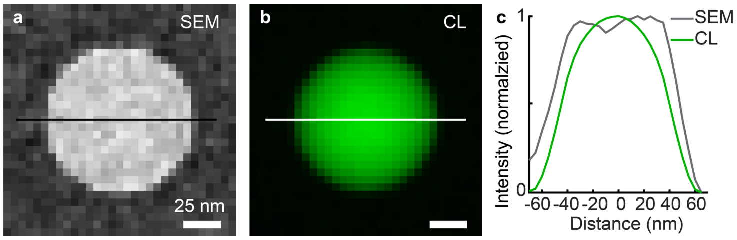


**Supplementary Figure 18: Simulated SEM and CL images of a 100-nm-diameter polystyrene bead.** (a) SEM image of a 100 nm bead simulated using CASINO by using equal contributions of the secondary-electron and backscattered-electron coefficients. (b) Simulated CL image of the bead simulated in CASINO using the energy absorbed within the bead. (c) Cross-sectional intensity profiles along the lines marked in a,b.

#### Supplementary note 12. Auto-CL from mammalian cells

**Supplementary Figure 19** shows the SEM and CL image of unstained HEK293T cells. The green (wavelengths below 560 nm) and magenta (wavelengths above 560 nm) CL channels exhibited much fewer photon counts compared to cells stained with Hoechst and MitoTracker

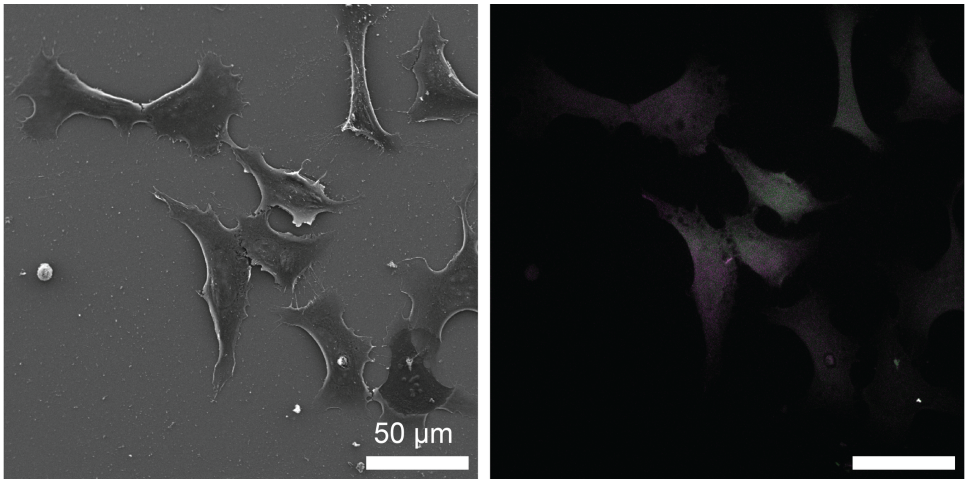


**Supplementary Figure 19: Auto-CL from mammalian cells** (a) SEM and (b) CL images of unstained mammalian HEK293T cells in the wavelength range above 560 nm (green) and below 560 nm (magenta) corresponding to Hoechst and MitoTracker Red detection channels. Green: 0–115 photons, Magenta: 0–35 photons.

Red dyes. The auto-CL signal was distributed throughout the cell and no intracellular features were visible. Imaging was performed with a beam energy of 4 keV, 6.45 mm working distance and ~12,000 incident electrons per pixel per frame (200 pA current). The pixel size for these experiments was 300 nm.

#### Supplementary note 13. Mitochondrial distribution in fungal conidia

**Supplementary Figure 20** compares the distributions of nuclei and mitochondria before and after conidial germination. In the non-germinated conidium, the mitochondrial signal was uniformly distributed across the cytoplasm, whereas after germination, this signal lost uniformity within the germ tube.

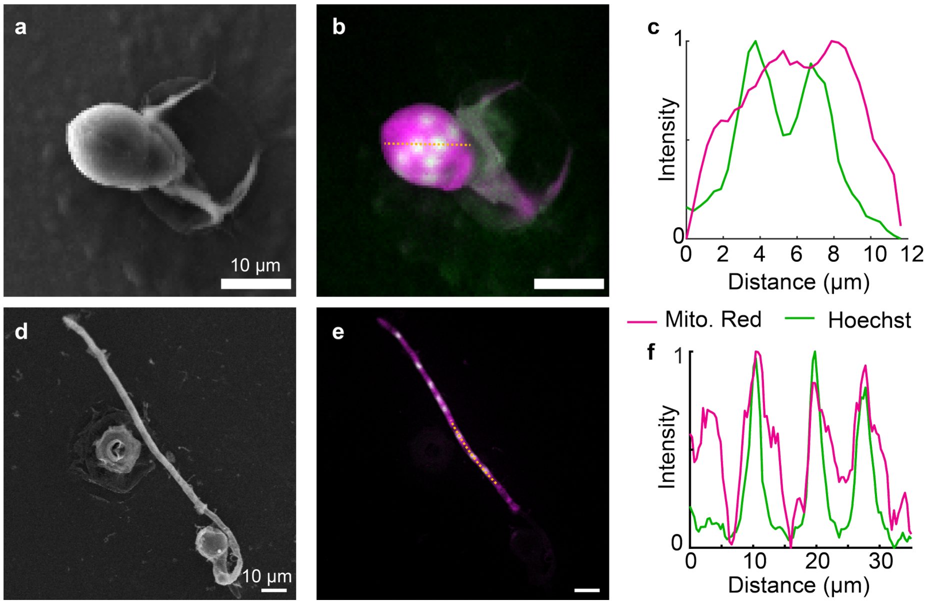


**Supplementary Figure 20: Distribution of mitochondria and nuclei in nongerminated and germinated conidia.** (a) SEM and (b) CL images of a non-germinated conidium labeled with Hoechst and MitoTracker Red to visualize nuclei and mitochondria. (c) Normalized CL intensity profiles of Hoechst and MitoTracker Red along the dotted line in b. (d) SEM and (e) CL images of a germinated conidium labeled with Hoechst and MitoTracker Red. (f) Normalized CL intensity profiles of Hoechst and MitoTracker Red along the germ tube in e. Mitotracker Red is shown in magenta (spectral collection: above 624 nm) and Hoechst is shown in green (spectral collection: below 560 nm).

#### References


1. Abdul Rehman, S. *et al.* Multicolor cathodoluminescence imaging of single lanthanide nanoparticles. *Nat. Commun.* **16**, 1–13 (2025).

2. Chang, S. & Prata, A., Jr. Geometrical theory of aberrations near the axis in classical off-axis reflecting telescopes. *J. Opt. Soc. Am. A Opt. Image Sci. Vis.* **22**, 2454–2464 (2005).

3. Lee, J.-H., Gomez, I. J., Sitterle, V. B. & Meredith, J. C. Dye-labeled polystyrene latex microspheres prepared via a combined swelling-diffusion technique. *J. Colloid Interface Sci.* **363**, 137–144 (2011).

4. Chen, C. *et al.* Multiplexed live-cell profiling with Raman probes. *Nat. Commun.* **12**, 3405 (2021).

5. Drouin, D. *et al.* CASINO V2.42: a fast and easy-to-use modeling tool for scanning electron microscopy and microanalysis users. *Scanning* **29**, 92–101 (2007).

6. Goldstein, J. I. *et al.* *Scanning Electron Microscopy and X-Ray Microanalysis*. (Springer New York, 2017).
